# Detection of Alzheimer’s Disease-Associated Proteins in Human Dermal Interstitial Fluid

**DOI:** 10.64898/2026.11.25.769243

**Authors:** Jihyun (Luna) Hwang, Bruce Schaar, Thomas W. Redvanly, Skylar Weiss, Phyllis A. Tameilau, Abel Bermudez, Fernando J. Garcia-Marqués, Alexandra N. Trelle, Tran T. Nguyen, Dan Ilyn, Elliot Brna, Maria T. Dulay, Kathleen L. Poston, Holden T. Maecker, Sharon J. Pitteri, Elizabeth C. Mormino, Joseph M. DeSimone

## Abstract

Dermal interstitial fluid (ISF) bathes skin cells and dense cutaneous nerve networks, yet its neurological protein content, especially Alzheimer’s disease (AD)-associated proteins, remains poorly characterized. To our knowledge, this is the first study to measure core AD-associated proteins in human dermal ISF. We measured BD-pTau217 and NfL using NULISAqpcr in dermal ISF from five older adults with matched plasma and amyloid PET and five younger adults. Dilution-corrected apparent BD-pTau217 concentrations were higher in ISF than in matched plasma, whereas NfL concentrations were lower. We detected 84 of 129 NULISAseq CNS targets in every ISF sample, including tau species and proteins linked to neuronal, synaptic, and glial function. Phosphorylated tau values overlapped between age groups. Mass spectrometry in seven additional healthy volunteers identified brain-associated proteins, including DPYSL2 and CNTN1. These findings show that AD-associated proteins are detectable in dermal ISF; their quantitative accuracy, origin, and relationship to AD pathology remain to be established.

## Introduction

Dermal interstitial fluid (ISF) surrounds cells in the dermis and lies between the vascular and lymphatic compartments. Molecules from the bloodstream enter the interstitial space through the microvasculature, while molecules released by cells in the surrounding tissue can also accumulate within this compartment before draining into the lymphatics^1^. Dermal ISF therefore contains a broad range of blood- and tissue-associated analytes, including glucose, electrolytes, metabolites, therapeutic drugs, antibodies, cytokines and other proteins^1–5^. Continuous glucose monitoring provides the most established clinical example of biomarker measurement in dermal ISF, demonstrating that physiological information can be repeatedly obtained from this compartment through minimally invasive access to the skin^1^.

Advances in microneedle array patch (MAP)-based sampling have substantially broadened the range of analytes that can be recovered from human dermal ISF in a minimally invasive manner^3–5^. In particular, proteomic studies of dermal ISF collected with microneedle-based devices have identified hundreds of proteins whose composition closely resembles that of matched plasma and serum^6–8^, with most immunoglobulin classes present at plasma-like proportions^9^. More recently, Jiang et al. identified more than 2,000 proteins in dermal ISF, nearly all of which were also detected in paired serum, including more than 600 disease-associated proteins^4^. Hung et al. further reported that total protein concentration in dermal ISF was approximately 44% of that in matched fingerstick plasma and that a shared set of abundant proteins, including albumin, immunoglobulins, and apolipoproteins, largely overlapped between the two fluids and accounted for more than 85% of each proteome^5^.

Despite this breadth, proteins associated with the nervous system have received little attention in dermal ISF, even though the dermis is densely innervated by sensory and autonomic nerve fibers. Previous studies have identified neurological disease-associated proteins in human skin, including tau and phosphorylated tau in skin and cutaneous nerve fibers^10,11^, and phosphorylated α-synuclein in skin biopsies from patients with synucleinopathies^12^. However, these studies examined skin tissue rather than dermal ISF. In dermal ISF, neurological applications have focused mainly on therapeutic drug monitoring, such as levodopa in Parkinson’s disease^13,14^. For Alzheimer’s disease (AD), ISF studies of extracellular amyloid-β (Aβ) and tau have focused on brain ISF sampled by invasive microdialysis in transgenic animal models^15,16^, and microneedle-based sensors for AD biomarkers have so far shown only analytical or preclinical feasibility, including in transgenic mice^17,18^. To date, no paired clinical study has established whether AD biomarkers can be detected in human dermal ISF or how their levels relate to those in matched plasma^19^.

Addressing this gap is particularly relevant for AD. AD can be defined biologically using biomarkers of its underlying pathology, including cerebral amyloid and tau deposition assessed by positron emission tomography (PET) and AD-associated protein biomarkers measured in cerebrospinal fluid (CSF) and plasma^20^. These biomarkers are increasingly used in clinical settings to support differential diagnosis^21–24^ and eligibility determination for recently approved anti-amyloid monoclonal antibody treatments^25,26^. Importantly, it has long been recognized that abnormalities in AD biomarkers emerge years before cognitive impairment becomes apparent^27–29^. Early detection of AD in clinically asymptomatic individuals provides opportunities to study disease progression^28–30^ and evaluate interventions aimed at delaying the onset of dementia^31^. Ongoing prevention trials of anti-amyloid monoclonal antibodies in cognitively unimpaired individuals with biomarker evidence of brain amyloid, which already use plasma biomarkers for prescreening and eligibility^32,33^, further highlight the potential future need for scalable, minimally invasive strategies for large-scale population testing.

Amyloid PET and CSF biomarkers remain reference standards, but their cost, limited accessibility and, for lumbar puncture, invasiveness make them poorly suited to widespread or frequent testing^24,34^. Recent advances in blood-based biomarker testing have improved the accessibility of AD biomarker measurements, with plasma phosphorylated tau at threonine 217 (pTau217) emerging as a particularly accurate indicator of AD-associated amyloid pathology^35^. The diagnostic performance of plasma pTau217 has been demonstrated across multiple analytical platforms, including mass spectrometry (MS) and immunoassays^36,37^. Alternative blood sampling approaches, such as dried blood spot and dried plasma spot collection, may further improve accessibility but remain subject to preanalytical challenges and require further validation for unsupervised self-collection^38,39^. Dermal ISF represents a complementary biofluid for investigating AD-associated proteins, as it can be sampled without venipuncture in a minimally invasive and potentially self-administrable manner.

The investigation of low-abundance proteins in dermal ISF has historically been limited by both sampling and analytical constraints. Many conventional sampling approaches require lengthy collection times and yield small sample volumes^1,3,5^. Recent advances in rapid MAP-based ISF collection and ultrasensitive protein measurement provide an opportunity to address these limitations^5,40^. The Nucleic acid-Linked Immuno-Sandwich Assay (NULISA) combines immunoassay specificity with DNA-based signal amplification and background suppression, enabling highly sensitive and multiplexed detection of low-abundance proteins^40,41^. Using small sample volumes, NULISA assays have been used to simultaneously measure core AD and central nervous system (CNS)-associated biomarkers in plasma, including pTau217, Aβ42, neurofilament light chain (NfL) and glial fibrillary acidic protein (GFAP), together with broader proteins related to inflammation, synaptic function and neuronal injury^41,42^.

Here, we examined whether AD and other CNS-associated proteins are detectable in human dermal ISF collected with a MAP-based ISF sampling device^5^. We used the NULISAqpcr AD 5-Plex assay and NULISAseq CNS Disease Panel 120 to investigate AD-associated biomarkers and broader CNS-associated protein profiles in dermal ISF from older and younger adults, with matched plasma and amyloid PET data available for the older cohort. To complement these targeted assays, we performed untargeted MS-based proteomics on dermal ISF from an independent cohort of seven healthy adults, focusing on the identification of brain-associated proteins based on a human proteome distribution atlas^43^. To our knowledge, this exploratory study is the first to measure core AD protein biomarkers in human dermal ISF alongside matched plasma and amyloid PET, and to broadly profile CNS-associated proteins in this biofluid. This work establishes a foundation for further investigation of dermal ISF as a minimally invasive biofluid for AD- and CNS-associated biomarker analysis.

## Results

### Cohort demographics

Three participant cohorts were included to investigate AD-associated protein biomarkers and broader CNS-associated protein profiles in human dermal ISF (**Fig. 1**; **Supplementary Table 1**). The older cohort comprised five participants aged 64–80 years (mean = 73.2, standard deviation [SD] = 5.9), with dermal ISF, plasma, and amyloid PET measurements available for each participant. All older participants were enrolled in the Stanford Alzheimer’s Disease Research Center (ADRC)^44,45^. Amyloid PET values ranged from −6 to 89 CL, including three amyloid-negative and two amyloid-positive participants (**Table 1**). ISF and plasma samples were collected on average 53 days apart (SD = 53 days, range 1–109 days). The young cohort was recruited directly from the community and comprised five healthy volunteers aged 25–33 years (mean = 28.2 years, SD = 3.1). This group provided dermal ISF samples only. An independent MS cohort comprised seven healthy volunteers recruited directly from the community aged 24–57 years (mean = 32.1, SD = 11.9) whose dermal ISF samples underwent untargeted proteomic profiling.

**Fig. 1.**
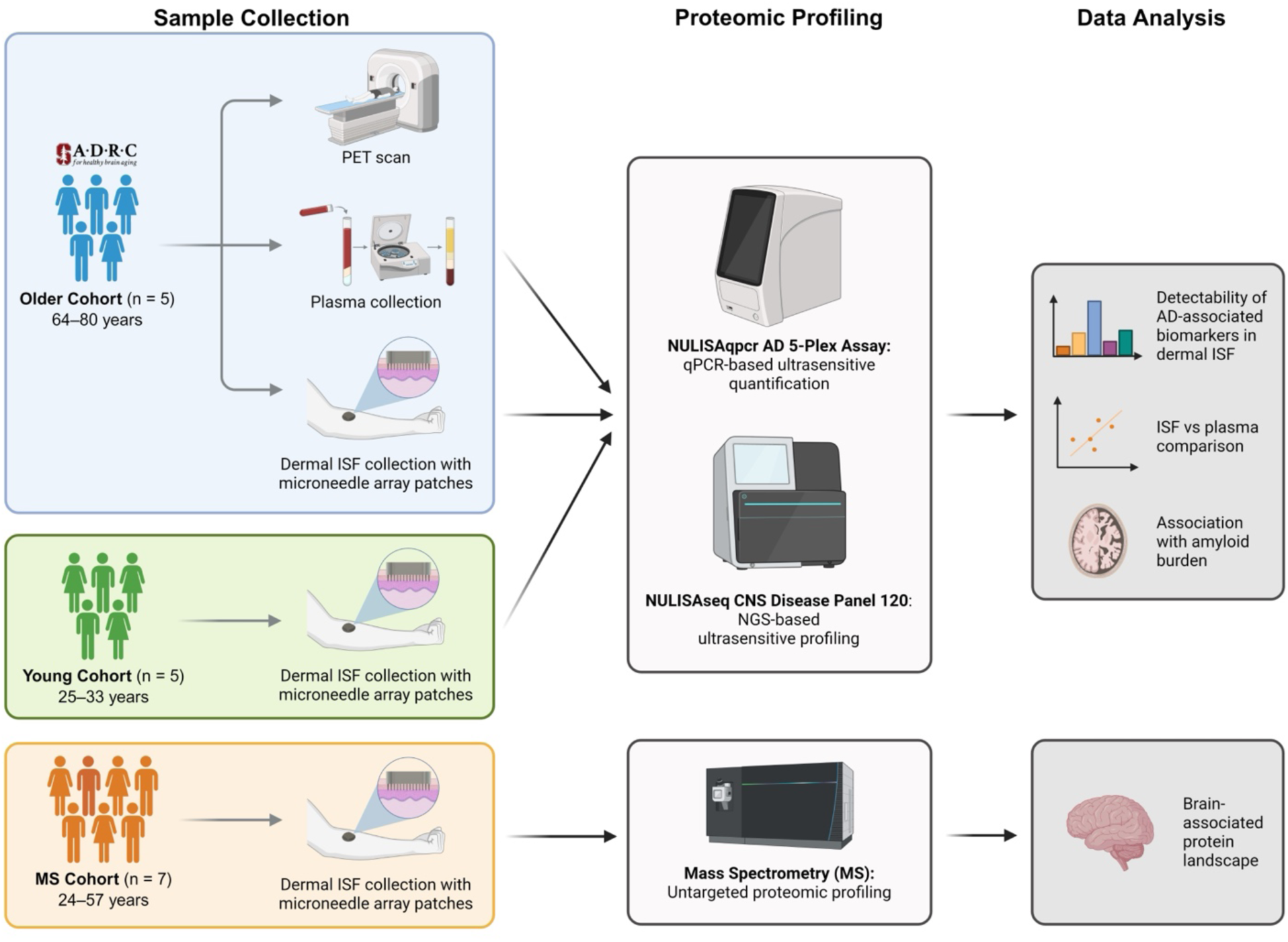
Study design and experimental workflow. Schematic overview of sample collection, proteomic profiling, and downstream data analyses. NGS, next-generation sequencing; qPCR, quantitative polymerase chain reaction. Created in BioRender. Hwang, L. (2026) https://BioRender.com/10od2qc.

**Table 1.** Demographic and clinical characteristics of the older cohort.

| **Parti-cipant ID** | **Age (years)** | **Sex** | **Amyloid PET (CL)** | **Amyloid PET Visual Read** | **Consensus diagnosis\*** | **ISF-plasma collection interval (days)\*\*** | **ISF-PET collection interval (days)\*\*** |
|---|---|---|---|---|---|---|---|
| **oa1** | 64 | F | 8 | Negative | NC | −108 | 0 |
| **oa2** | 75 | M | 22 | Negative | MCI AD | +45 | −31 |
| **oa3** | 72 | M | 82 | Positive | NC | +3 | 0 |
| **oa4** | 80 | F | 89 | Positive | MCI AD | +109 | −7 |
| **oa5** | 75 | F | −6 | Negative | NC | +1 | 0 |
| **Mean (SD)** | 73.2 (5.9) |  | 39.0 (43.7) |  |  |  |  |

*\* Clinical impression was made independently of amyloid PET status.*
*\*\*Negative and positive intervals indicate ISF collection before and after plasma/PET collection, respectively. CL, Centiloid; MCI AD, mild cognitive impairment with a suspected etiology of Alzheimer’s disease; NC, normal cognition; SD, standard deviation.*

### Dermal ISF sampling in older and young cohorts

Dermal ISF was collected from the volar forearm using the modified puncture-out-and-press (POP) device^5^ with either small or large collection plates (**Supplementary Fig. 1**; **Supplementary Table 2**). The two plate sizes differed in collection surface area and nominal applied pressures (25 and 20 kPa, respectively), but not in device materials or sampling procedures. Because ISF yield depends on the applied pressure gradient driving flow through the tissue, as described by Darcy’s law, plate size was expected to primarily affect the volume collected^5^. After collection, dermal ISF was recovered from the collection plates in 100 µL of Dulbecco’s phosphate-buffered saline (DPBS) by centrifugation. All assays were performed on these diluted samples, hereafter referred to as eluates. Each older participant underwent a single ISF collection due to time constraints during clinical visits, whereas eluates from three separate collection sites were pooled for each young participant. Collection plates and toppers used for the young and MS cohorts also underwent RNase decontamination because the ISF samples were intended for additional analyses. Dilution-corrected values reported throughout this study account for sample-specific dilution factors and assume a linear assay response and complete analyte recovery, neither of which has been verified in this matrix. Collected volumes and dilution factors for each sample are provided in **Supplementary Table 3**.

### Differential detectability and quantification of AD biomarkers in dermal ISF

To evaluate the detectability and quantifiability of AD-associated protein biomarkers in dermal ISF, the NULISAqpcr AD 5-Plex assay was performed on ISF and matched plasma samples from five older participants, along with ISF samples from five young participants. Based on the assay-reported thresholds for the limit of detection (LOD) and lower limit of quantification (LLOQ; **Supplementary Table 4**), brain-derived (BD)-pTau217 was quantifiable in all ten ISF samples and NfL in eight. In contrast, Aβ42 was undetected in eight ISF samples, and the two reported concentrations were below the LOD (**Supplementary Fig. 2**; **Source Data**). GFAP concentrations were reported for seven of ten ISF samples but were all below the LLOQ (five between the LOD and LLOQ and two below the LOD; undetected in the remaining three; **Supplementary Fig. 2**; **Source Data**). Both Aβ42 and GFAP were quantifiable in matched plasma samples (**Supplementary Fig. 2**; **Source Data**). Apolipoprotein E ε4 (APOE4) detection status was identical between dermal ISF and matched plasma in all five older participants, consistent with available APOE genotypes determined using a Fluidigm single-nucleotide polymorphism (SNP) fingerprint panel (**Fig. 2b**). APOE4 was undetected in ISF from all five young participants (**Source Data**).

**Fig. 2.**
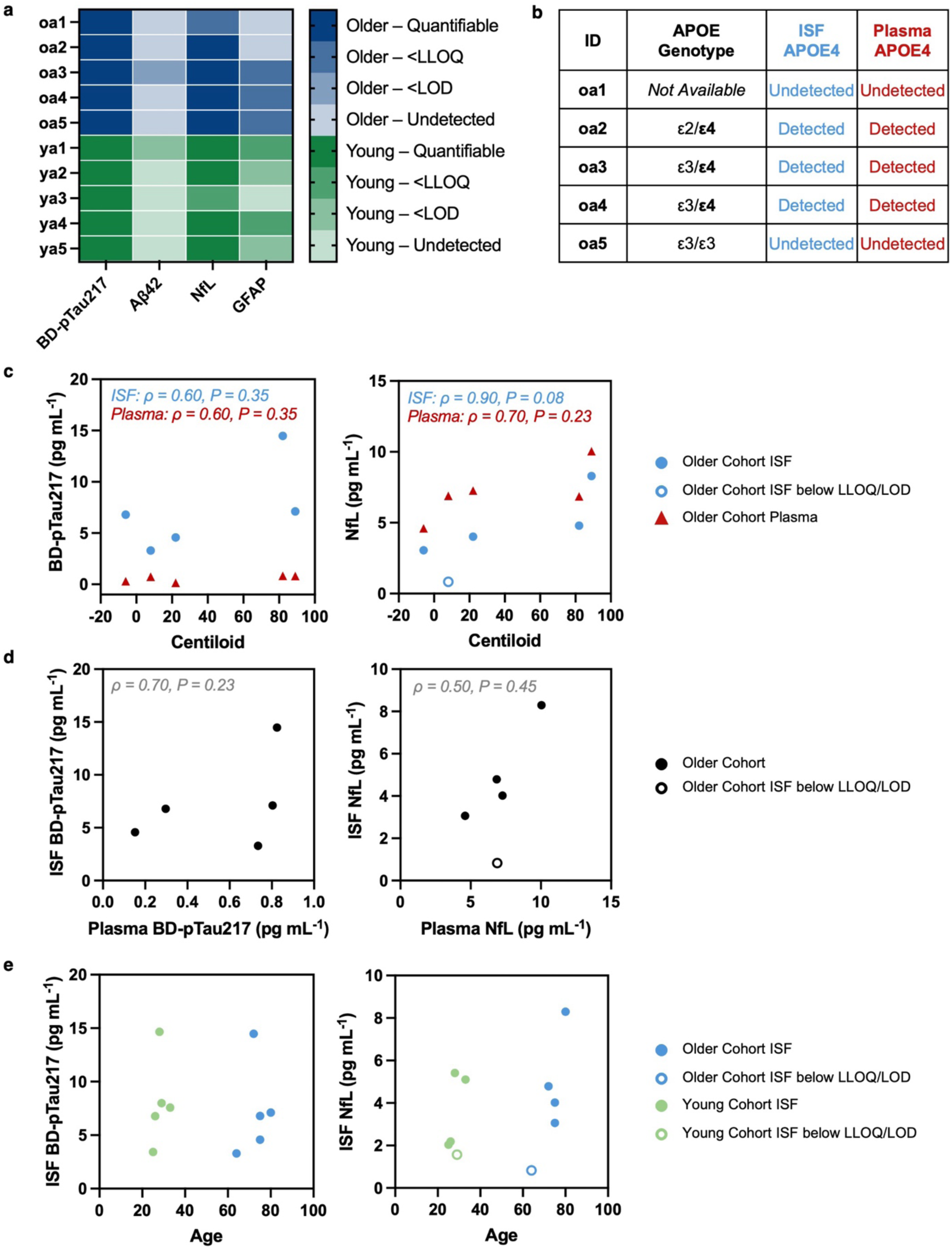
Detection and apparent concentrations of core AD protein biomarkers in dermal ISF and plasma using the NULISAqpcr AD 5-Plex assay. **a**, Detectability of BD-pTau217, Aβ42, NfL and GFAP in dermal ISF. Measurements were classified as quantifiable, below the lower limit of quantification (LLOQ), below the limit of detection (LOD), or undetected (no signal reported by the assay). **b**, Qualitative APOE4 detection in matched ISF and plasma samples from the older cohort, with available *APOE* genotypes shown for reference. **c**, BD-pTau217 and NfL concentrations in matched ISF and plasma plotted against amyloid PET Centiloid values in the older cohort. **d**, Relationships between matched ISF and plasma concentrations of BD-pTau217 and NfL in the older cohort. **e**, ISF concentrations of BD-pTau217 and NfL plotted against participant age. ISF concentrations in c–e were corrected for sample dilution by multiplying the measured concentration by the corresponding dilution factor, assuming a linear assay response. Measurements above the LOD but below the LLOQ were retained as estimated concentrations for statistical analyses. Each symbol in c–e represents an individual participant. Spearman’s correlations (ρ) and exact two-sided P values are shown in c and d. Data underlying this figure are provided in the Source Data file.

Comparisons of participant-matched dermal ISF and plasma samples revealed analyte-specific differences in measured concentrations (**Fig. 2c; Supplementary Fig. 2**). Following correction for sample-specific dilution factors (**Supplementary Table 3**), BD-pTau217 showed 4.5- to 30.2-fold higher apparent concentrations in dermal ISF than in matched plasma across all five older participants (**Fig. 2c**; **Source Data**). This difference was not solely attributable to dilution correction: even before correction, BD-pTau217 concentrations in ISF samples (0.37–1.46 pg mL^-1^) were comparable to or higher than those in plasma (0.15–0.82 pg mL^-1^) in four of five participants (**Source Data**). Conversely, apparent NfL concentrations in dermal ISF were consistently lower, ranging from 0.12 to 0.83 times those in matched plasma, including one measurement below the LLOQ (**Fig. 2c**; **Source Data**). Aβ42 was largely undetected in dermal ISF (**Supplementary Fig. 2a**). Estimated dermal ISF GFAP concentrations, all below the LLOQ, were 0.03 to 0.07 times those in matched plasma in the three older participants with values above the LOD (**Supplementary Fig. 2b**; **Source Data**). Because the assay has not been analytically validated for dermal ISF, these ratios represent differences in measured concentrations rather than established differences in absolute protein concentrations between dermal ISF and plasma.

Although associations between ISF biomarker concentrations and amyloid PET CL values were not statistically significant in this small cohort, their magnitudes were comparable to those observed in plasma. Moderate positive correlations were observed for BD-pTau217 in both ISF and plasma (Spearman’s ρ = 0.60, P = 0.35 for both; **Fig. 2c**; **Supplementary Fig. 3**), while stronger positive correlations were observed for ISF NfL (Spearman’s ρ = 0.90, P = 0.08) and plasma NfL (Spearman’s ρ = 0.70, P = 0.23; **Fig. 2c**; **Supplementary Fig. 3**). These associations are shown separately for ISF and plasma in **Supplementary Fig. 3a** and **b**, respectively, to facilitate visualization of the correlations within each biofluid. Similarly, moderate but non-significant correlations were observed between paired ISF and plasma concentrations for BD-pTau217 (Spearman’s ρ = 0.70, P = 0.23) and NfL (ρ = 0.50, P = 0.45; **Fig. 2d**). Given the small sample size, only a perfect rank ordering would yield P < 0.05 in a two-sided Spearman test; these correlations should therefore be interpreted descriptively.

Notably, apparent BD-pTau217 concentrations in the young cohort overlapped with, and in some participants exceeded, those in the older cohort **(Fig. 2e)**. The highest concentration in the young cohort (14.7 pg mL⁻¹) was comparable to the maximum observed in the older cohort (14.5 pg mL⁻¹), which occurred in an amyloid PET-positive participant. NfL measurements also overlapped between cohorts. These observations should be interpreted cautiously because the cohorts differed in sample collection and processing procedures. Estimated blood contamination was uniformly higher in the young cohort (0.82–1.17%) than in the older cohort (0.23–0.71%; **Supplementary Fig. 7a; Source Data**), and matched plasma was unavailable from young participants.

### Broad profiling of CNS-related proteins in dermal ISF

To investigate the broader landscape of CNS-associated proteins in dermal ISF, samples from five older and five young participants were analyzed using the NULISAseq CNS Disease Panel 120. All ten samples passed assay quality control, with generally low target-specific coefficients of variation (CVs) and individual sample detectability ranging from approximately 74% to 85% (**Supplementary Fig. 4**). Of 129 evaluable targets, 84 (65%) were detected above the LOD in all ten ISF samples and 120 (93%) were detected in at least one sample (**Fig. 3a**; **Source Data**).

**Fig. 3.**
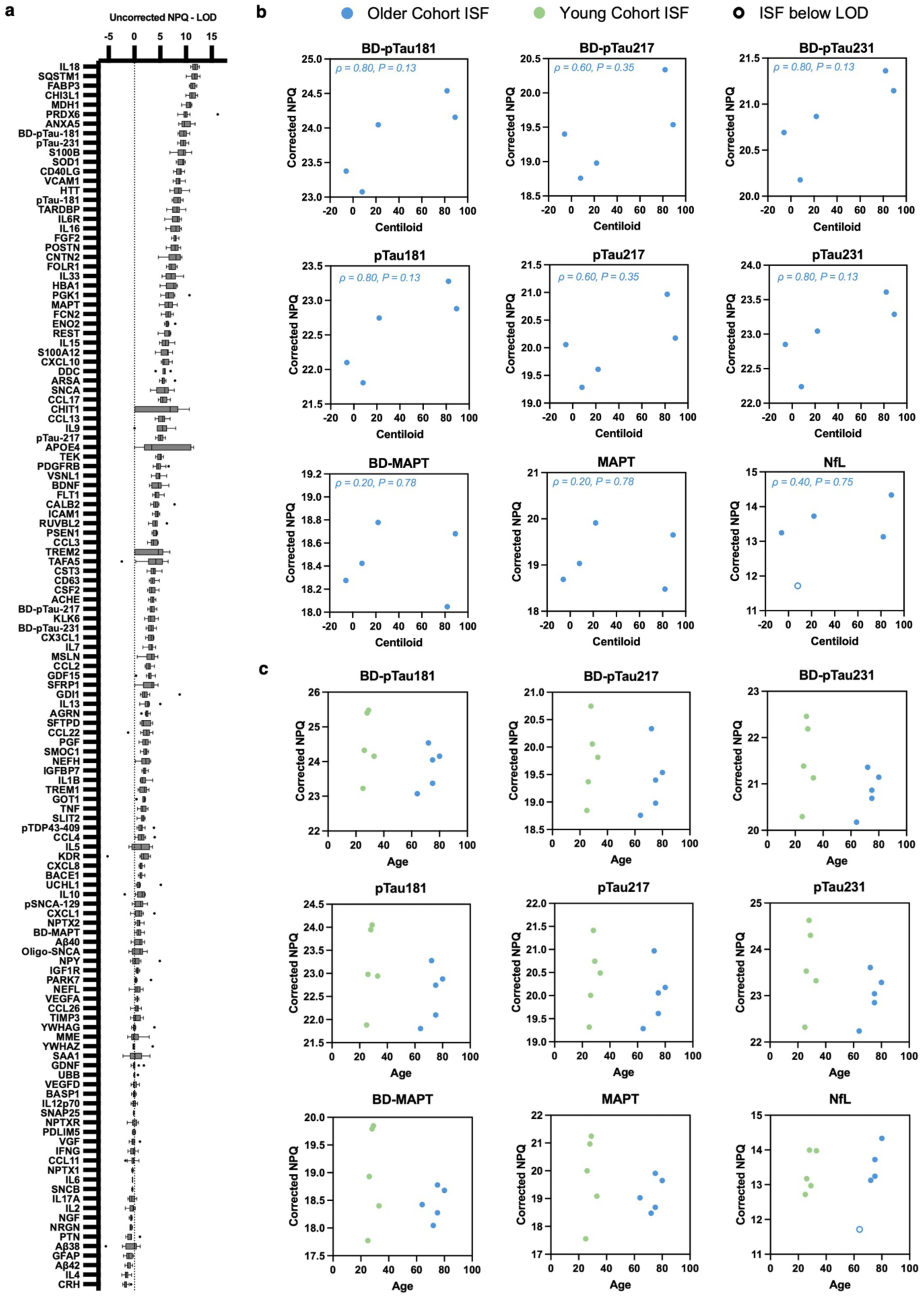
Broad profiling of CNS-associated proteins in human dermal ISF using NULISAseq CNS Disease Panel 120. **a**, Tukey box plots illustrating the target-specific detectability (uncorrected NPQ − LOD) of 129 protein targets across ten ISF samples. APOE and CRP, high-abundance targets for which NPQ values are not reported for sample types other than plasma or serum, were excluded. Targets are ranked in descending order of mean uncorrected NPQ − LOD values. The dotted line indicates the LOD threshold (uncorrected NPQ − LOD = 0), with positive values representing measurements above the LOD. Boxes span the 25th to 75th percentiles, with the median marked inside each box. Whiskers terminate at the furthest observations within 1.5 times the interquartile range from either quartile, with observations outside this range plotted separately. **b**, Associations between dilution-corrected NPQ values of selected AD-related proteins and amyloid PET Centiloid values in ISF from the older cohort. Measurements below LOD were excluded from statistical analyses. **c**, Dilution-corrected NPQ values of selected AD-related proteins plotted against participant age in the older and young cohorts. Each point represents an individual participant. Data underlying this figure are provided in the **Source Data** file. LOD, limit of detection; NPQ, NULISA Protein Quantification.

Among the targets with the largest detection margins (NPQ−LOD) were proteins involved in metabolism and antioxidant defense (e.g., FABP3, MDH1, PRDX6, and SOD1), glial and inflammation-related proteins (IL18, ANXA5, and S100B) and tau species. Notably, BD-pTau181, pTau231, and pTau181 ranked among the 15 targets with the largest mean detection margins. All six phosphorylated tau targets (pTau181, pTau217, pTau231, BD-pTau181, BD-pTau217, and BD-pTau231), as well as both total tau targets (MAPT and BD-MAPT), were detected in all ten samples. Synaptic and neuronal network-associated targets showed more heterogeneous detectability; BDNF, CALB2, and AGRN were detected in all samples, whereas NRGN, SNAP25 and NPTXR were largely undetected. Aβ42 and GFAP remained below the LOD in all ten ISF samples, consistent with their limited detectability in the AD 5-Plex assay. Hierarchical clustering of the 84 targets detected in all ten samples revealed heterogeneous relative abundance profiles across participants (**Supplementary Fig. 5**). Although individual proteins varied across samples, the overall proportion of detectable targets was comparable between the older and young cohorts (**Supplementary Figs. 4b and 6**), despite uniformly higher estimated blood contamination in the young cohort (**Supplementary Fig. 7a**).

We explored associations between protein measurements and cerebral amyloid burden in the older cohort (**Fig. 3b**). The six phosphorylated tau targets showed moderate to strong positive but non-significant correlations with amyloid PET CL values (ρ = 0.60–0.80; all P ≥ 0.13), whereas BD-MAPT and MAPT did not (ρ = 0.20; all P ≥ 0.78). Distributions of selected AD-associated proteins also overlapped between the older and young cohorts, without a consistent age-related pattern (**Fig. 3c**). The two amyloid PET-positive participants also had the highest estimated blood contamination in the older cohort (0.71% and 0.57% versus 0.23–0.30%; **Supplementary Fig. 7a; Source Data**). Within the older cohort, all six phosphorylated tau measures correlated more strongly with estimated blood contamination (ρ = 0.90–1.0) than with amyloid PET CL values (ρ = 0.60–0.80; **Fig. 3b; Source Data**). Amyloid status and sample composition therefore cannot be separated in these data.

To examine whether sample composition was associated with assay measurements, we evaluated relationships between overall target detectability, estimated blood contamination, and total protein input. Overall target detectability showed a weak positive correlation with estimated blood contamination (ρ = 0.19, P = 0.60; **Supplementary Fig. 7b**). For individual target-level analyses, dilution-corrected NPQ values were used to examine associations with estimated blood contamination (**Supplementary Fig. 7c**), accounting for sample-specific dilution to better reflect protein levels in the original ISF. Across the ten samples, phosphorylated tau species showed moderate positive correlations with estimated blood contamination (ρ = 0.39–0.48). Among the selected targets examined, SNCA (α-synuclein) showed a strong positive correlation with estimated blood contamination (ρ = 0.96, P < 0.0001; **Supplementary Fig. 7c**). This association is consistent with the known abundance of α-synuclein in erythrocytes, which can contribute to measured protein levels in blood-contaminated samples^46^. By contrast, HBA1 correlated only weakly with estimated blood contamination (ρ = 0.32, P = 0.37; **Supplementary Fig. 7c**). However, because estimated blood contamination and corrected NPQ values both incorporate sample-specific elution dilution factors, these correlations may partly reflect the shared dilution correction.

We next examined associations with total protein input to assess whether the amount of protein loaded into the assay influenced target detectability and measured signals. For individual target-level analyses, uncorrected NPQ values were used, as this analysis focused on the measured protein signals relative to the amount of protein introduced into the assay. Overall target detectability showed a weak positive correlation with total protein input (ρ = 0.23, P = 0.51; **Supplementary Fig. 8b**). Similarly, higher total protein input was not consistently associated with higher NPQ values across the other selected targets (ρ ≤ 0.59, P ≥ 0.08; **Supplementary Fig. 8c**), although SNCA showed a stronger positive correlation (ρ = 0.68, P = 0.03; **Supplementary Fig. 8c**). These findings suggest that variation in protein input alone did not readily explain the observed differences in overall detectability or target-level signals, although the small sample size prevents us from ruling out larger associations.

Finally, because sample-specific dilution corrections could influence cross-assay correlations, we compared BD-pTau217 and NfL measurements between the AD 5-Plex and CNS 120 assays using both uncorrected (raw) and dilution-corrected values (**Supplementary Fig. 9a** and **b**, respectively). Uncorrected measurements showed significant positive correlations for BD-pTau217 (ρ = 0.68, P = 0.03) and NfL (ρ = 0.70, P = 0.04). Positive correlations were also observed using dilution-corrected measurements for both BD-pTau217 (ρ = 1.0, P < 0.0001) and NfL (ρ = 0.88, P = 0.003), indicating that the direction of the cross-assay associations was consistent regardless of dilution correction. However, as both assays use the NULISA platform, the observed correlations indicate consistency in the relative ranking of samples across assays but do not constitute independent validation of the measurements.

### Mass spectrometry-based identification of brain-associated proteins in dermal ISF

To complement the targeted NULISA analyses and characterize the broader proteomic composition of dermal ISF, we performed untargeted MS-based shotgun proteomic analysis of ISF samples from the independent MS cohort (n = 7).

To characterize their tissue associations, we annotated the identified proteins using the global distribution atlas reported by Malmström et al.^43^, which integrates six protein and RNA expression atlases spanning 21 tissues and eight blood cell types. For each protein, a global label score (GLS) summarizes how confidently it is assigned to a given tissue or cell label across six sub-atlases, and the highest-scoring label is taken as its primary assignment.

Of the 930 proteins identified with MS, 253 were associated with a single primary tissue, of which 45 were associated with brain tissue (**Source Data**). To characterize this subset of proteins, we next evaluated the relative spectral abundance of proteins with annotations associated with brain tissue (n = 45; **Fig. 4**). Spectral counts were normalized and expressed as counts per thousand (CPT; **Fig. 4**). A primary brain label indicates tissue-associated expression rather than definitive anatomical origin. Brain-annotated proteins included proteins enriched in the CNS and peripheral nervous system, such as CKB, DPYSL2, BASP1, and CNTN1, each of which was detected in at least three of seven participants (**Source Data**). Five brain-assigned proteins (BASP1, SNCA, YWHAG, GDI1 and ENO2) are also targets of the NULISAseq CNS Disease Panel 120, and each was detected in at least four of ten ISF samples analyzed using NULISA (**Source Data**). Tau was identified in one of the seven participants, although its phosphorylation status could not be determined (**Source Data**). These data highlight the utility of human dermal ISF for detecting neurological proteins.

**Fig. 4.**
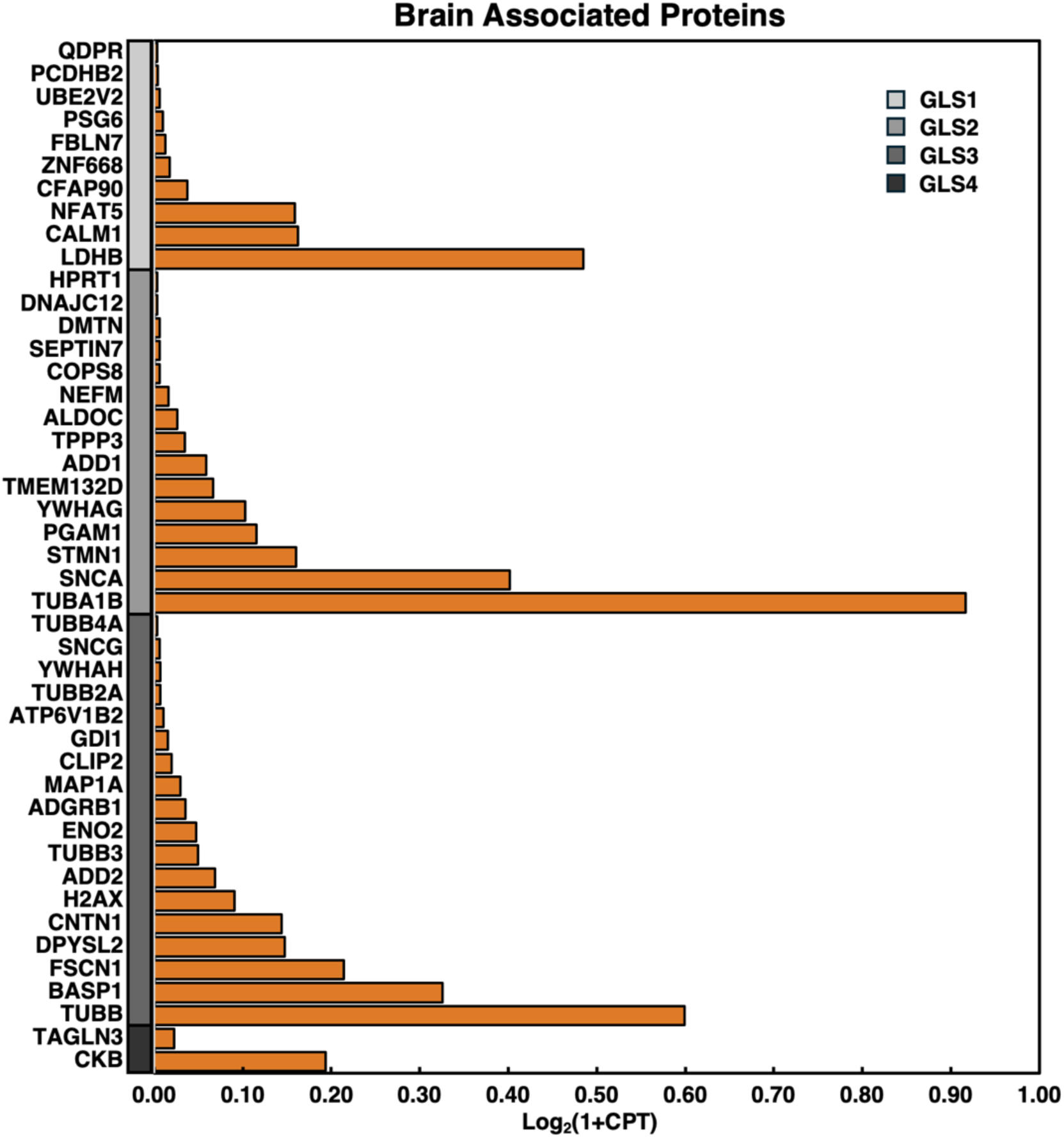
Brain-associated protein landscape of human dermal ISF identified by mass spectrometry. Relative spectral abundance, expressed as log_2_(1 + CPT), of proteins associated with brain tissue. Each bar represents one protein. The grayscale strip indicates its global label score (GLS), rounded to the nearest integer. CPT, spectral counts per thousand. Data underlying this figure are provided in the **Source Data** file.

## Discussion

This study investigated AD- and CNS-associated proteins in human dermal ISF by integrating targeted immunoassays with untargeted proteomic profiling. Of the 129 evaluable targets in the NULISAseq CNS Disease Panel 120, 84 (65%) were detected in all ten ISF samples and 120 (93%) in at least one, including phosphorylated and total tau species and neurofilament proteins, with several tau species among the targets with the largest detection margins. Apparent BD-pTau217 concentrations were consistently higher in dermal ISF than in matched plasma, whereas NfL concentrations were lower. Untargeted MS in an independent cohort provided complementary evidence for the presence of brain-associated proteins in dermal ISF. Together, these findings extend the known protein content of dermal ISF^4,5^ to proteins associated with the nervous system, including core proteins relevant for AD.

Comparison of the two NULISA assays revealed consistent patterns for several core AD biomarkers. BD-pTau217 and NfL were readily detectable in ISF using both assays, whereas Aβ42 and GFAP showed limited detectability in ISF despite being measurable in plasma using the AD 5-Plex assay. Positive correlations between BD-pTau217 and NfL measurements across assays further suggest consistent relative abundance patterns. The differential detectability of these biomarkers suggests that their analytical performance in plasma may not translate to dermal ISF. Whether these differences reflect physiological protein partitioning or matrix-dependent analytical effects remains to be determined.

The broader CNS 120 panel further revealed heterogeneous detectability among proteins with related molecular characteristics and biological functions. Multiple phosphorylated tau species and neurofilament-associated targets were consistently detected in ISF, whereas several smaller proteins, including Aβ42 and neurogranin, showed limited detectability. This pattern does not support a simple relationship between molecular weight and detectability, consistent with previous observations that molecular weight alone does not explain protein partitioning between ISF and plasma^5^, although the molecular weights of full-length proteins may not represent those of the fragments recognized by individual immunoassays. Among the Aβ species, Aβ38 and Aβ40 were detected in some ISF samples, but Aβ42 was not. Because plasma Aβ42 concentrations are roughly an order of magnitude lower than those of Aβ40^37^, its limited detectability may partly reflect limited assay sensitivity after elution. Given the approximately 7- to 17-fold dilution in the AD 5-Plex assay, the assay-reported Aβ42 LOD corresponds to approximately 6–15 pg mL⁻¹ in undiluted ISF (**Supplementary Tables 3** and **4**), which may limit detectability if endogenous ISF concentrations are low. Aβ42 is also prone to aggregation and to adsorption onto sample tubes and other polymer surfaces^47–49^, which may further reduce its recovery from the protein-poor ISF eluate. Differences in target-specific assay sensitivity and epitope recognition may therefore contribute to the heterogeneous detectability observed across the panel.

Untargeted MS provided complementary evidence for the neurological protein content of dermal ISF. Because MS does not rely on antibodies, the detection of brain-associated proteins, including several targets also detected by NULISA, provides antibody-independent support for their presence in dermal ISF, although the two approaches were applied to independent cohorts. MS also identified brain-associated proteins not included in the NULISA panel, such as CKB, DPYSL2 and CNTN1, suggesting that the neurological protein content of dermal ISF extends beyond the targets included in the NULISA panel. These proteins participate in normal cellular and neuronal functions, and their detection in dermal ISF from healthy adults does not necessarily indicate neurological pathology. Even though MS identified several brain-associated proteins, tau was identified by MS in only one of seven participants, and its post-translational modification status could not be determined. This limited detection highlights the complementary value of ultrasensitive targeted assays for measuring low-abundance CNS proteins.

The biological origin of these proteins remains an important unresolved question. Dermal ISF contains molecules exchanged with the bloodstream as well as molecules released by cells in the surrounding tissue^1,5^, which may include cutaneous nerve fibers. Brain- or CNS-derived proteins may reach dermal ISF through clearance into the systemic circulation followed by transcapillary transport into the dermis; however, if the higher apparent BD-pTau217 concentrations in ISF reflect true differences in protein abundance, passive transfer from the bloodstream alone may be insufficient to explain them, and local protein contributions or differential retention and clearance may play a role. One candidate local source is cutaneous nerve fibers, in which tau and phosphorylated tau have been detected^10,11^. BD-tau assays were designed to preferentially detect low molecular weight tau isoforms and to exclude the high molecular weight ‘big tau’ isoform that predominates in peripheral nerves^50–52^. However, tau in human skin has been reported to consist mainly of low molecular weight isoforms, with big tau not detected^10^. Whether BD-tau assays distinguish skin-derived tau from CNS-derived tau, and how they perform in dermal ISF, have not been examined; therefore, local cutaneous contributions to the BD-pTau217 signal in ISF cannot be excluded. Alternatively, CNS-derived proteins might reach the skin through CSF-mediated transport along peripheral nerves. A recent tracer study in mice demonstrated size-selective movement of CSF-administered nanoparticles into peripheral nerve compartments^53^. Whether endogenous CNS-associated proteins, including tau, can reach human dermal ISF through this pathway remains unknown.

In addition to physiological differences between ISF and plasma, sampling-related protein release and matrix-dependent assay responses may contribute to the observed differences in apparent biomarker concentrations. Elevated pTau217 relative to venous plasma has also been reported in upper-arm capillary blood collected with lancet- or microneedle-based devices, whereas NfL and GFAP showed better agreement^54–56^. This elevation was observed in healthy volunteers^57,58^, persisted in samples processed shortly after collection^54,56,58^, and extended to NULISA-measured BD-pTau217^56,58^ and Simoa-measured BD-Tau^58^, suggesting that neither delayed processing nor a single assay platform explains these observations. Proposed explanations include the presence of small amounts of ISF in capillary blood samples^38,56^, release of proteins from tissue or cells activated during collection^56^, release of pTau217 from cutaneous nerve terminals^54^, and carryover of platelets, leukocytes or extracellular vesicles^56^.

As dermal ISF in this study was also collected by MAP-based skin puncture, such mechanisms may have contributed to the high apparent BD-pTau217 concentrations in dermal ISF. Many of the most strongly detected CNS 120 targets were cytosolic proteins, raising the possibility of puncture-related release. Some, such as SOD1, are also abundant in erythrocytes, suggesting that minor hemolysis during ISF collection may contribute to their signals. Consistent with this, SNCA, which is abundant in erythrocytes^46^, showed a strong positive correlation with estimated blood contamination in our ISF samples. The associations between phosphorylated tau measurements and estimated blood contamination in the older cohort may also reflect puncture-related tissue disruption rather than blood-derived tau alone. Finally, matrix-dependent assay responses in the low-protein, buffer-diluted eluate could inflate apparent concentrations.

The relationship between dermal ISF biomarkers and cerebral AD pathology remains preliminary. Apparent BD-pTau217 and NfL concentrations measured with the AD 5-Plex assay, as well as several phosphorylated tau species measured with the CNS 120 panel, correlated positively with amyloid PET CL values, consistent in direction with plasma BD-pTau217 associations reported in cognitively unimpaired older adults^59^. However, none of these associations were statistically significant. Their interpretation is further complicated by the higher estimated blood contamination in the two amyloid PET-positive participants, making it difficult to distinguish associations with cerebral amyloid burden from those with sample composition. Moreover, apparent ISF BD-pTau217 concentrations in several young participants were comparable to those observed in the older cohort, despite the low expected prevalence of cerebral amyloid pathology at their ages^60^. The uniformly higher estimated blood contamination and elevated SNCA signals in the young cohort may partly reflect differences in sampling procedures, including the pooling of ISF from three collection sites (**Supplementary Fig. 7**; **Source Data**). Although these differences in sampling complicate this comparison, the overlap in apparent BD-pTau217 concentrations raises the possibility that ISF measurements are influenced by factors independent of cerebral amyloid pathology, including the biological, sampling-related and analytical factors discussed above. Whether AD protein profiles in dermal ISF reflect cerebral pathology or provide information distinct from blood-based biomarkers remains to be established in larger cohorts.

Although these findings provide an initial characterization of CNS proteins in dermal ISF, this study has several limitations. A central analytical limitation is that NULISA has not been validated for dermal ISF. No procedural blank (elution buffer passed through an unused device), dilutional linearity or spike-recovery experiment was performed; therefore, the ISF values are assay-reported estimates. Future studies should establish analytical performance in dermal ISF through assessments of dilutional parallelism, spike recovery, precision and quantitative range, while systematically investigating the effects of blood contamination and local tissue contributions on individual protein measurements. Comparisons of buffer-diluted and undiluted plasma, together with measurements of BD and total tau species in matched ISF and plasma, may help distinguish matrix-dependent responses from biological differences between the two biofluids.

Additional limitations include small cohort sizes and differences in sampling procedures, recruitment and demographic composition between the older and young cohorts (**Supplementary Table 1**). Although ISF and plasma were obtained from the same older participants, samples were collected 1–109 days apart. Matched plasma was also unavailable for the young cohort. Larger cohorts with simultaneously collected ISF and plasma, accompanied by amyloid or tau PET, will be essential for determining whether AD protein profiles in dermal ISF relate to cerebral amyloid and tangle pathology. Measuring matched plasma with the same multiplex panel would enable panel-wide comparisons of ISF and plasma protein profiles, and applying targeted and untargeted methods to the same samples would clarify cross-platform agreement.

This study demonstrates that AD-associated and other CNS proteins are detectable in human dermal ISF, expanding the known proteomic profile of this biofluid. Establishing the analytical reliability and biological origins of these measurements will be necessary to determine whether dermal ISF can complement blood-based biomarkers in the detection and monitoring of AD.

## Methods

### Ethical statement

Human dermal ISF samples analyzed in this study were collected as part of a larger human-subjects research protocol approved by the Stanford University Institutional Review Board (IRB; protocol no. 80484). Participants were eligible for the study if they were 18 years of age or older. Exclusion criteria included a history of skin conditions that could predispose participants to adverse reactions to skin puncture; active infection, open wounds, rash, or skin breakdown on the forearms; and a known allergy to acrylates. Written informed consent was obtained from all participants before study procedures were performed.

Participants in the older cohort were recruited through the Stanford ADRC^44,45^. All five participants underwent ^18^F-florbetaben amyloid PET/magnetic resonance imaging (MRI) and received clinical diagnoses through a multidisciplinary consensus meeting involving a panel of neurologists, neuropsychologists, and research staff. For each participant, the clinical diagnosis established closest to the date of amyloid PET scan was used for analysis. The clinical studies were approved by the Stanford University IRB (protocol nos. 33727 and 74217), and written informed consent was obtained from all participants.

### ISF collection device designs and fabrication

A modified version of the version C (clinical) POP device reported by Hung et al.^5^ was used for dermal ISF collection. The original design was modified by integrating the two collection plates and the bracket into a single 3D-printed component. All collection plate perforations were standardized to 600 µm in diameter, compared with the mixture of 500- and 600-µm perforations in the original design. Two collection plate sizes were used: the small version retained the original bracket dimensions, with a collection surface area of 294 mm^2^, whereas the large version had an increased surface area of 373 mm^2^. Under an applied load of 750 g, these corresponded to nominal pressures of 25 and 20 kPa, respectively (**Supplementary Table 2**).

MAPs were 3D-printed using a prototype Carbon S2 printer with KeySplint Soft Clear resin (Catalog no. 4220161, KeyPrint). The remaining 3D-printed components of the POP device were fabricated using a Carbon M2 printer with KeySplint Soft Clear resin or KeySplint Hard resin (Catalog no. 4220004, KeyPrint), as appropriate for each component (**Supplementary Fig. 1)**.

All printed components were sonicated twice in 100% isopropanol (IPA) for 30 s per cycle before post-curing. UV post-curing was performed using a Dentamid PCU LED N2 UV oven (Dreve no. 4317) at 90% intensity for 32 min, under air for collection plates and toppers and under nitrogen for the remaining components (**Supplementary Fig. 1**).

Following post-curing, collection plates and toppers were sonicated once in IPA and dried with pressurized air. Because ISF samples from the young and MS cohorts were also collected for other analyses not reported here, collection plates and toppers used for these cohorts underwent additional RNase decontamination using RNaseZAP (Thermo Fisher Scientific) for 1 min, followed by two 30-s sonication cycles in nuclease-free water. Pairs of MAPs were placed in protective autoclave rings, packaged in sterilization pouches, and autoclaved using a pre-vacuum cycle at 121 °C (250 °F) for 30 min, followed by a 5-min drying cycle.

### Human dermal ISF sampling

Dermal ISF was collected using the POP sampling procedure previously described by Hung et al.^5^, with the device modifications described above. Each participant in the older cohort underwent a single ISF collection on the right volar forearm. For the young cohort, three consecutive collections were performed at separate sites, with two on the right forearm and one on the left. Each collection used a new POP device, and additional collections were performed with participant consent. Participants in the MS cohort were sampled using the large collection plate (**Supplementary Table 2**).

For each collection, the collection plate and topper were weighed together in a Petri dish using an analytical balance (XSR105, Mettler Toledo). The sampling site was warmed for 5 min using a disposable hand warmer (HotHands), during which two sterilized MAPs were assembled with the collection plate. Following skin disinfection with a 70% IPA pad, the assembly was positioned on the cleaned area within the applicator stand. Skin puncture was performed by deploying a spring-loaded applicator (MPatch Micro Applicator, Micropoint Technologies) modified with a 25-N spring (PC031-281-7500-MW-0599-CG-N-IN, The Spring Store) once at each of four predefined positions on the applicator stand.

The MAPs were then removed without displacing the collection plate, and the topper was placed over the plate. A thin-film force sensor (RP-C-MK01X, Qinlorgo) was positioned on the topper, and approximately 750 g of applied load via thumb pressure was maintained for 5 min. The collection plate and topper were carefully removed from the skin and weighed to determine the mass of ISF collected. The punctured skin site was photographed, cleaned with an alcohol pad, and covered with an adhesive bandage.

### ISF sample recovery, pooling, and storage

ISF was recovered from the collection plate using a procedure adapted from Hung et al.^5^. Following collection and weighing, the collection plate and topper were separated, and 100 µL of DPBS was pipetted onto the topper. The topper was then reassembled with the collection plate, and the assembly was placed in a custom adapter fitted onto a 15-mL conical tube, followed by centrifugation at 2,000 × g for 10 s (Sorvall XR Pro, Thermo Scientific). The upper (recovered eluate) and lower (sediment) fractions of the centrifuged sample were transferred into separate microcentrifuge tubes. Both fractions were stored at −80 °C until further processing or analysis.

Only the recovered eluate was used for downstream analyses to minimize contamination by intact red blood cells. For the young cohort, recovered eluates from the three collection sites were pooled to generate a single sample per participant. For the MS cohort, recovered eluates from one or two collection sites were analyzed per participant; when two were available, they were pooled (**Source Data**).

### Estimation of ISF volume and dilution factors

Collected ISF volume was estimated from the measured mass, assuming a density of 1 mg/µL. The sample-specific elution dilution factor (*DF_Elution_*) was calculated as:

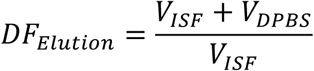

where *V_ISF_* represents the estimated ISF volume and *V_DPBS_* represents the total volume of DPBS used for elution (100 µL per collection, or 200 or 300 µL for eluates pooled from two or three collections; **Source Data**). Additional dilution introduced during sample preparation for the NULISAqpcr AD 5-Plex and NULISAseq CNS Disease Panel 120 was accounted for separately (**Supplementary Table 3**).

### Total protein quantification in dermal ISF

Protein concentrations in recovered eluates were measured using a bicinchoninic acid (BCA) assay (Catalog no. A55865, Thermo Fisher Scientific), with bovine serum albumin as the standard. The assay was performed according to the manufacturer’s instructions, with all reaction volumes reduced tenfold. Following incubation at 37 °C for 30 min in a thermal cycler (C1000 Touch, Bio-Rad) with a lid temperature of 105 °C to prevent evaporation, absorbances were measured at 560 nm with NanoDrop One (Thermo Fisher Scientific). Eluate protein concentrations were calculated using a standard curve fit with a quadratic model. Protein concentrations in the original ISF were estimated by multiplying the measured eluate concentrations by sample-specific elution dilution factors. Total protein input for the CNS 120 assay was calculated by multiplying measured eluate protein concentration by the volume of eluate loaded into the assay (**Supplementary Table 3; Source Data**).

### Assessment of blood contamination in dermal ISF

Blood contamination in recovered eluates was estimated by UV-Vis absorbance using a custom oxyhemoglobin method on NanoDrop One (Thermo Fisher Scientific). Oxyhemoglobin concentrations were calculated from absorbance at 414 nm using a molar extinction coefficient of 524,280 M^-1^cm^-1^ and a molecular weight of 64,500 g/mol, assuming fully oxygenated hemoglobin. Blood contamination (%) was determined by correcting the measured oxyhemoglobin concentrations for sample dilution and expressing them relative to an assumed whole-blood hemoglobin concentration of 150 mg/mL, as previously described by Hung et al.^5^.

### Plasma collection and processing

Venous blood was collected into EDTA tubes and centrifuged at 2,000 × g for 10 min at 4 °C within 2 h of collection. Plasma was aliquoted into polypropylene tubes and stored at −80 °C until analysis.

### Amyloid PET acquisition and analysis

Amyloid PET images were acquired on a Signa 3T PET/MRI system (GE Healthcare) with simultaneous acquisition and time-of-flight capability. Following intravenous injection of 8.1 mCi of ¹⁸F-florbetaben, imaging data from the 90–110 min post-injection interval were reconstructed into four 5-min frames using standard reconstruction methods and MR-based attenuation correction (ZTE or Dixon). The frames were aligned and combined into a single image. Participant-specific regions of interest (ROIs) were generated from structural MRI using FreeSurfer v7 and the Desikan aparc + aseg atlas. PET signal was extracted from the co-registered summed images using these ROIs in native space. Global cortical SUVRs were obtained by normalizing cortical uptake to uptake in the whole cerebellum. SUVRs were converted to CL values using the equation reported by Royse et al.^61^ (CL = 157.15 × SUVR − 151.87).

Qualitative amyloid status was determined by majority consensus among three physicians (two neuroradiologists and one nuclear medicine physician) trained in amyloid PET interpretation, based on the ^18^F-florbetaben images acquired 90–110 min post-injection. Scans were classified as amyloid+ if at least two of the three readers rated the scan as positive. All readers were blinded to clinical diagnosis.

### *APOE* genotyping

Apolipoprotein E *(APOE)* genotyping was obtained from the National Centralized Repository for Alzheimer’s Disease and Related Dementias (NCRAD) using a Fluidigm SNP fingerprint panel. *APOE* genotype (ε2/ε3/ε4) was determined using allelic combinations of single nucleotide variants rs7412 and rs429358. *APOE* genotype was available for four of the five individuals in the older adult cohort.

### NULISAqpcr AD 5-Plex assay

NULISAqpcr AD 5-Plex Assay (Alamar Biosciences) was performed by the Human Immune Monitoring Center (HIMC) at Stanford University, using the automated ARGO HT system. For each ISF sample, 30 µL of recovered eluate was combined with 5 µL of DPBS, whereas plasma samples were loaded directly at 35 µL per well. The assay included four replicate calibrator samples, low- and high-concentration controls each run in duplicate, and four negative controls. Values were calculated using an Absolute Quantitation Master Curve approach, with qPCR-based detection and data processing performed using the ARGO HT system and Alamar Command Center (ACC).

Concentrations of BD-pTau217, Aβ42, NfL, and GFAP were reported in pg mL^-1^, whereas APOE4 was reported qualitatively as detected or undetected. ISF concentrations were corrected for sample-specific elution dilution factors and the additional 35/30 dilution introduced during assay preparation (**Supplementary Table 3**):

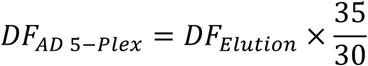

Analyte-specific LOD, LLOQ, and upper limits of quantification are provided in Supplementary Table 4.

### NULISAseq CNS Disease Panel 120

NULISAseq CNS Disease Panel 120 (Alamar Biosciences) was performed by the HIMC at Stanford University using the automated ARGO HT system. The panel comprises 131 targets; APOE and CRP were excluded from detectability analyses because NPQ values are not reported for sample types other than plasma or serum, yielding 129 evaluable targets.

For each ISF sample, a sample-specific volume of recovered eluate was diluted with DPBS to a final volume of 55 µL. The assay included three sample controls, four negative controls, and three inter-plate controls (IPCs). Following automated processing, pooled libraries were sequenced using an AVITI next-generation sequencing system (Element Biosciences). Data were processed using ACC and NULISA Analysis Software (NAS), with normalization to internal controls and IPC, followed by log_2_ transformation to obtain NULISA Protein Quantification (NPQ) values.

Sample-specific dilution factors were calculated by accounting for both ISF elution and additional dilution during assay preparation:

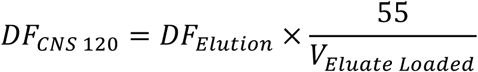

where *V_Eluate Loaded_* represents the volume of recovered eluate used to prepare each sample (**Supplementary Table 3**).

NPQ values were corrected for sample-specific dilution using a procedure provided by Alamar Biosciences. Briefly, NPQ values were converted to the linear scale, adjusted for dilution, and transformed back to the log₂ scale as follows:

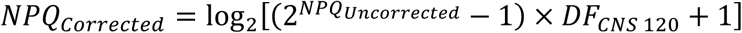

Target detectability was assessed by comparing uncorrected NPQ values with target-specific LODs (**Source Data**). For heatmap visualization in **Supplementary Fig. 5**, dilution-corrected NPQ values were standardized to z-scores by subtracting the target-specific mean and dividing by the corresponding sample standard deviation across all ten ISF samples. Target-specific CVs were calculated on the linear scale from internal control-normalized read counts of three sample control replicates, using only values above the LOD, as in the quality control report generated by the NAS. NEFH was excluded from CV calculations because sample control values were below the LOD. The resulting values were identical to those in the report (**Source Data**).

### Mass spectrometry sample preparation and data acquisition

Samples were prepared as previously described^5^ with minor modifications. Dermal ISF proteins (25 µg per sample) were prepared in 50 µL of 50 mM ammonium bicarbonate (Sigma-Aldrich). Reduction was carried out at 65 °C for 1 h using 10 mM tris(2-carboxyethyl)phosphine (Sigma-Aldrich), followed by alkylation with freshly prepared iodoacetamide (15 mM; Sigma-Aldrich) at room temperature for 45 min in the dark. Protein digestion was conducted at 37 °C for 18 h using 1 µg of sequencing-grade trypsin (Thermo Scientific), with enzyme-to-protein mass ratio of 1:25 (w/w). Peptides were subsequently dried in a speed vacuum concentrator (LabConco).

The resulting dermal ISF tryptic peptides were desalted as follows: Tryptic peptides were reconstituted in 13 µL of 0.1% formic acid in LC/MS grade water (Fisher Scientific). Using 0.6 µL bedding C18 resin ZipTip pipette tips (Sigma-Aldrich) and a 10 µL pipette, ZipTips were conditioned with 0.1% formic acid in 100% acetonitrile (Fisher Scientific) followed by an equilibration step with 0.1% formic acid in LC/MS grade water (equilibration buffer). Peptides were then loaded onto the ZipTips, washed twice in equilibration buffer, and eluted with 0.1% formic acid in acetonitrile/water (80:20, v/v). A 40-µL aliquot of the corresponding solution was used for each conditioning, equilibration, wash, and elution step. At each step, the solution was aspirated and dispensed through the ZipTip 10 times. The process was repeated twice starting from the equilibration step to increase peptide yield. The desalted peptides were dried as described above.

Tryptic peptides were reconstituted in 15 µL of 0.1% formic acid in water, and a 2 µL aliquot was loaded onto a PepMap Neo C18 trapping column (Thermo Fisher Scientific) using a Dionex Ultimate Rapid Separation liquid chromatography system (Thermo Fisher Scientific) at a constant flow rate of 5 µL/min for 10 minutes. Peptides were separated by reversed-phase liquid chromatography using mobile phase A, consisting of 0.1% (v/v) formic acid in LC-MS grade water and mobile phase B, consisting of 0.1% (v/v) formic acid in acetonitrile. Tryptic peptides were further resolved on a heated (65 °C) 25-cm long analytical column (CoAnn Technologies) packed in-house with 1.7-µm BEH C18 particles (Waters Inc.). The flow rate was set to 0.3 µL/min throughout the chromatographic gradient, which consisted of an initial 6-min hold at 2% mobile phase B, a linear increase from 2% to 35% mobile phase B over 125 min, an increase from 35% to 85% over 5 min, and a final 5-min hold at 85%. The column was returned to 2% mobile phase B for equilibration for 10 min before the next sample injection. Each sample was analyzed in triplicate. Eluted peptides were ionized using a Nano-spray Flex Ion Source (Thermo Fisher Scientific) coupled to an Orbitrap Eclipse Tribrid mass spectrometer (Thermo Fisher Scientific) with an applied voltage of 2.2 kV. The ion transfer tube temperature was set at 275 °C. Full-scan MS1 spectra were acquired in the Orbitrap with a m/z range of 375–1800 and a mass resolution of 240,000. The RF lens was set to 30% with maximum injection time of 35 ms. Data-dependent MS2 acquisition was performed using Top-Speed mode with a cycle time window of 1 s and the precursor mass intensity threshold for MS2 selection set to 5,000. Dynamic exclusion was enabled for 30 s with a mass tolerance of ±10 ppm, excluding isotopes. Precursor ions were isolated in the quadrupole using an isolation window of 0.7 m/z and fragmented by higher-energy collisional dissociation (HCD) at a normalized collision energy of 28%. MS2 spectra were acquired in the linear ion trap at the turbo scan rate with the automatic gain control (AGC) target set to Standard and a maximum injection time of 50 ms.

### Mass spectrometry proteomic data analysis

The resulting protein spectral count matrix comprised seven biological replicates each with three technical replicates (**Source Data**). Of the 975 protein entries in the spectral count matrix, 930 had at least one spectral count in any injection and were retained for downstream analysis.

Tissue and cell annotations were obtained from the global distribution atlas^43^. Proteins were matched to the atlas by UniProt ID, and primary assignments, classification categories and GLS values were taken directly from the atlas. Proteins without a matching entry were considered unassigned. In the global atlas, a protein receives one point for each single-label assignment and 0.45 points for each multilabel assignment to a given tissue or cell label, and no points from sub-atlases in which it is not identified, so the GLS also reflects how consistently a protein is identified across sub-atlases^43^.

For **Fig. 4**, spectral counts were normalized separately for each injection by dividing the spectral count of each protein by the total spectral count across all proteins in that injection and multiplying by 1,000 to obtain counts per thousand (CPT). CPT values were averaged across the three technical replicate injections for each participant, transformed as log₂(1 + CPT), and then averaged across the seven participants. The resulting values for the 45 brain-associated proteins are shown in **Fig. 4**. GLS values were rounded to the nearest integer.

### Statistical analysis and figure preparation

No statistical method was used to predetermine sample size because of the exploratory nature of the study. Individual participants were treated as independent biological replicates.

Spearman’s rank correlation was used to assess associations between biomarker measurements and amyloid PET CL values, estimated blood contamination and total protein input, as well as correlations between biomarker measurements across biofluids and assays. Associations between overall target detectability and estimated blood contamination or total protein input were also evaluated using Spearman’s rank correlation. Exact two-sided P values were calculated. Given the exploratory nature of this study and the small sample sizes, P values were not adjusted for multiple comparisons and are reported descriptively.

For the NULISAqpcr AD 5-Plex assay, measurements above the LOD but below the LLOQ were retained using assay-reported concentration estimates. For both NULISA assays, measurements below the LOD and undetected measurements were excluded from correlation analyses. Simple linear regression was used to obtain fitted lines and coefficients of determination (R^2^) where indicated. Hierarchical clustering and heatmap visualization were performed using the NULISAseqR package, with z-score-standardized, dilution-corrected NPQ values and samples grouped by cohort.

Statistical analyses and figure preparation were performed using GraphPad Prism (version 11.1.0; GraphPad Software), R (version 4.6.1; R Foundation for Statistical Computing) and Microsoft Excel (Microsoft 365). Additional figures and schematics were prepared using BioRender.com and Microsoft PowerPoint (Microsoft 365).

## Acknowledgements

We thank all participants who volunteered for this study. We also acknowledge Martin Schneider, Paul Newswanger, and Andrea Otte for their assistance with clinical study coordination, and Eileen Misquez and Jamie Tran for administrative and logistical support. We also thank Andy H. Hung for technical advice, and Niyati Jhaveri and other members of the Alamar Biosciences team for their guidance.

J.H. acknowledges support from the Stanford Cancer Institute (SCI; a National Cancer Institute-designated Comprehensive Cancer Center), and Canary Center at Stanford School of Medicine. T.W.R. acknowledges support from National Institutes of Health (NIH) Molecular Biophysics Training Program (T32 GM136568). D.I. and E.B. acknowledge support from the Office of Naval Research under grant N000142512260.

## Author Contributions

J.M.D. and E.C.M. conceived the project. J.H., S.W., A.N.T., B.S., T.T.N., H.T.M., E.C.M. and J.M.D. designed the NULISA experiments. J.H., T.W.R., A.B., S.J.P. and B.S. designed the MS experiments. J.H., T.W.R., D.I. and E.B. developed and fabricated the dermal ISF collection devices. J.H., T.W.R. and D.I. performed dermal ISF collections. S.W. and P.A.T. contributed to plasma sample collection and processing and the provision of amyloid PET data. T.T.N. performed the NULISA experiments. J.H. analyzed the NULISA data and prepared the corresponding figures, with input from A.N.T., B.S., and E.C.M. A.B. performed the MS experiments. T.W.R. analyzed the MS data and prepared the corresponding figures, with input from F.J.G.-M., B.S. and S.J.P. M.T.D. performed exploratory analyses and contributed to the interpretation of study data. K.L.P. contributed to study oversight and manuscript review. J.H. drafted the manuscript, with contributions from T.W.R. to the MS-related sections. J.H., J.M.D., E.C.M., M.T.D. and B.S. acquired funding for the study. All authors reviewed and edited the manuscript.

## Data Availability

Source data are provided with this manuscript.

