## Supplementary Information for "Detection of Alzheimer’s Disease-Associated Proteins in Human Dermal Interstitial Fluid"

*Corresponding authors: spitteri@stanford.edu (S.J.P.), bmormino@stanford.edu (E.C.M.), jmdesimone@stanford.edu (J.M.D.)

### Supplementary Figures

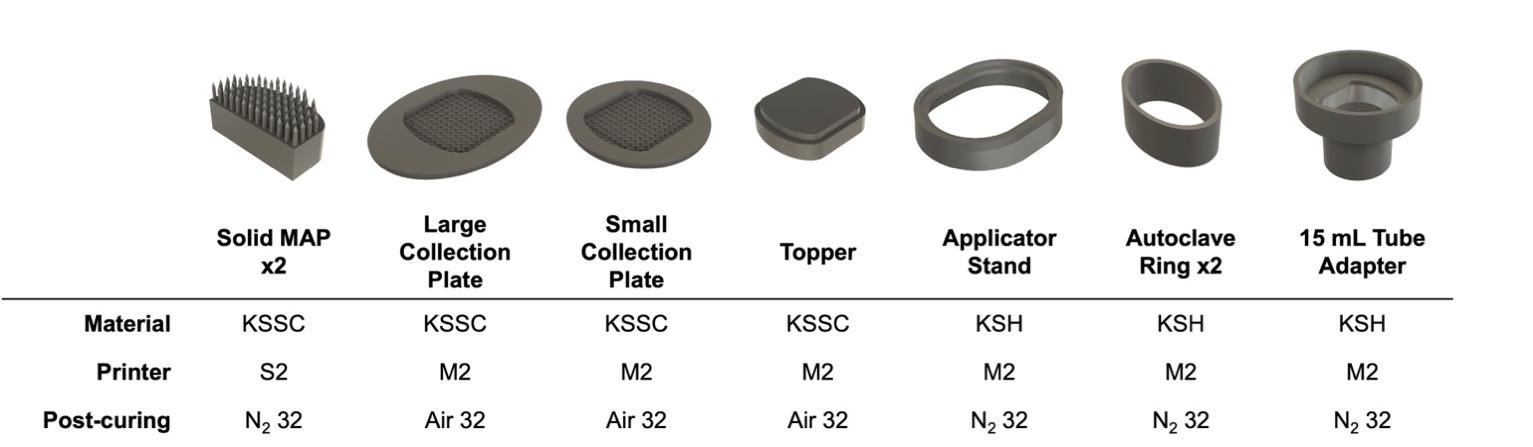

**Supplementary Fig. 1 | Components and fabrication of the Puncture-Out-and-Press (POP) device used for human dermal ISF sampling**. Resin materials, Carbon 3D printers and UV post-curing conditions are indicated for each component. Component illustrations are not to scale. MAP, microneedle array patch; KSSC, KeySplint Soft Clear; KSH, KeySplint Hard; S2, prototype Carbon S2 printer; M2, Carbon M2 printer; N_2_ 32, UV post-curing at 90% intensity for 32 min under nitrogen; Air 32, UV post-curing at 90% intensity for 32 min in air.

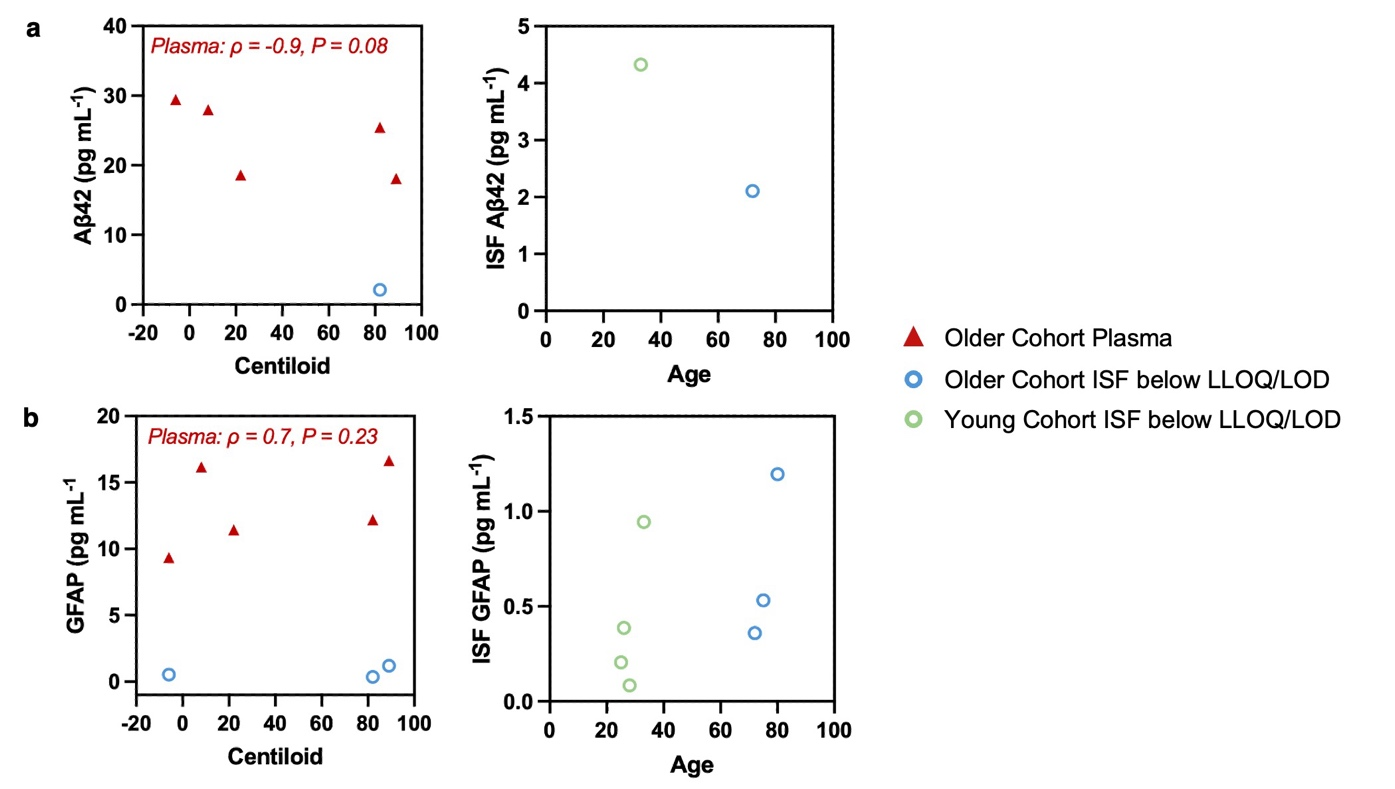

**Supplementary Fig. 2 | Aβ42** **and GFAP concentrations in dermal ISF and plasma measured using the NULISAqpcr AD 5-Plex assay. a**, Aβ42 concentrations in matched ISF and plasma plotted against amyloid PET Centiloid (CL) values in the older cohort (left), and ISF concentrations plotted against participant age in the older and young cohorts (right). **b**, Corresponding plots for GFAP. ISF concentrations were corrected for sample-specific dilution factors. Undetected measurements were omitted from the plots. Spearman’s ρ and exact two-sided P values are shown for correlations between plasma concentrations and amyloid PET CL values. Each symbol represents an individual participant. LOD, limit of detection; LLOQ, lower limit of quantification. Data underlying this figure are provided in the **Source Data file**.

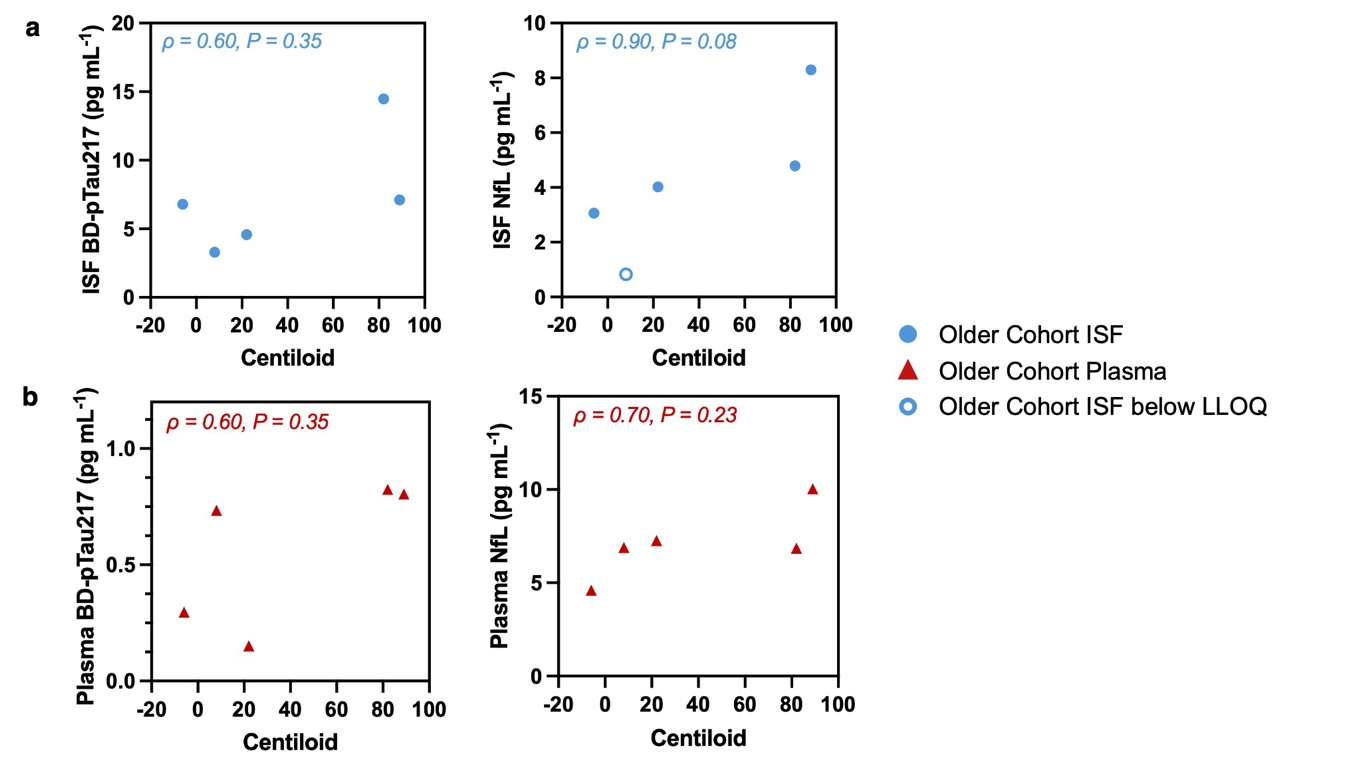

**Supplementary Fig. 3 | Associations of BD-pTau217 and NfL concentrations with amyloid PET Centiloid values**. **a**, BD-pTau217 (left) and NfL (right) concentrations measured using the NULISAqpcr AD 5-Plex assay in dermal ISF, plotted against amyloid PET Centiloid (CL) values in the five older participants. **b**, Corresponding concentrations in matched plasma plotted against amyloid PET CL values. ISF concentrations were corrected for sample-specific dilution factors. Spearman’s ρ and exact two-sided P values are shown. The measurement above the limit of detection (LOD) but below the lower limit of quantification (LLOQ) was retained as estimated concentration for statistical analyses. Data underlying this figure are provided in the **Source Data** file.

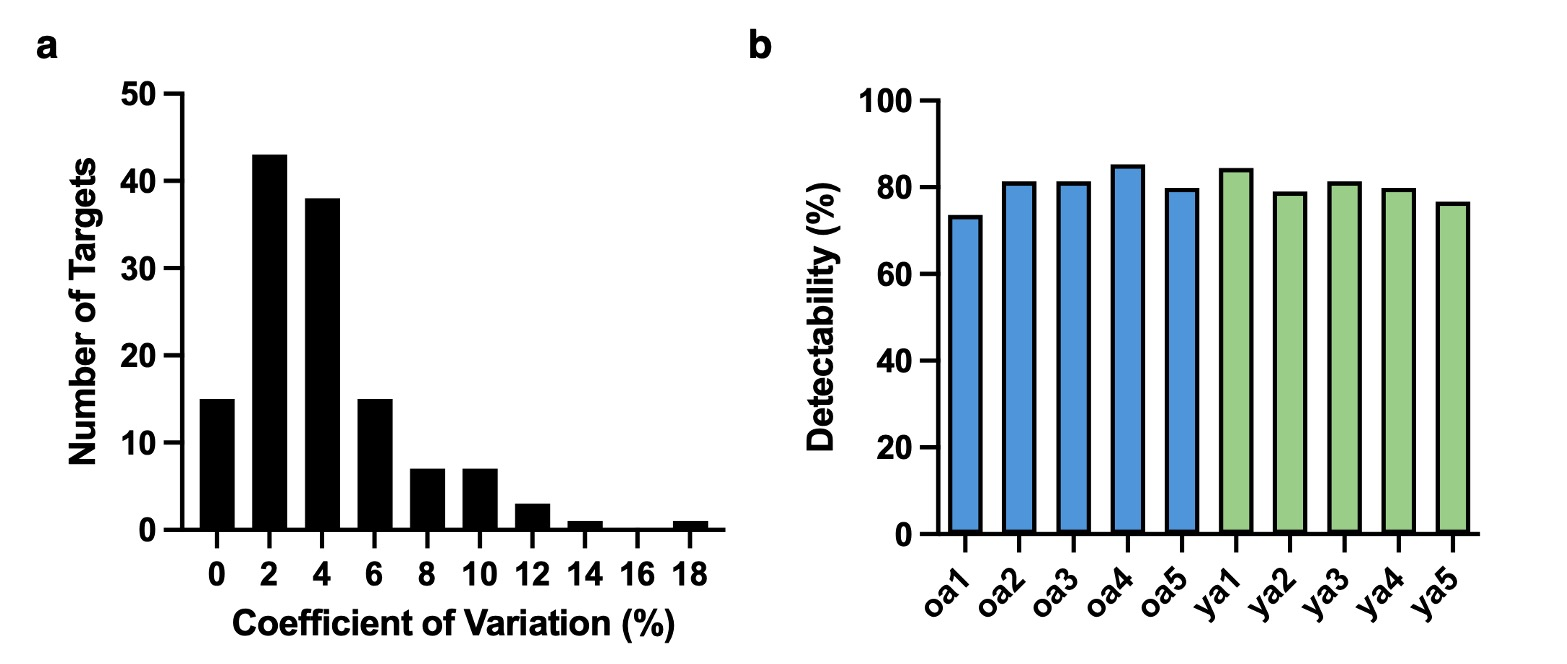

**Supplementary Fig. 4 | Analytical precision and quality control of the NULISAseq CNS Disease Panel 120.** **a**, Distribution of target-specific coefficients of variation (CVs) for 130 targets, calculated from three sample control replicates using only values above the LOD. NEFH was excluded because its sample control values were below the LOD. **b**, Percentage of the 129 evaluable targets detected above their respective LODs in individual ISF samples from the older and young cohorts. Data underlying this figure are provided in the **Source Data** file.

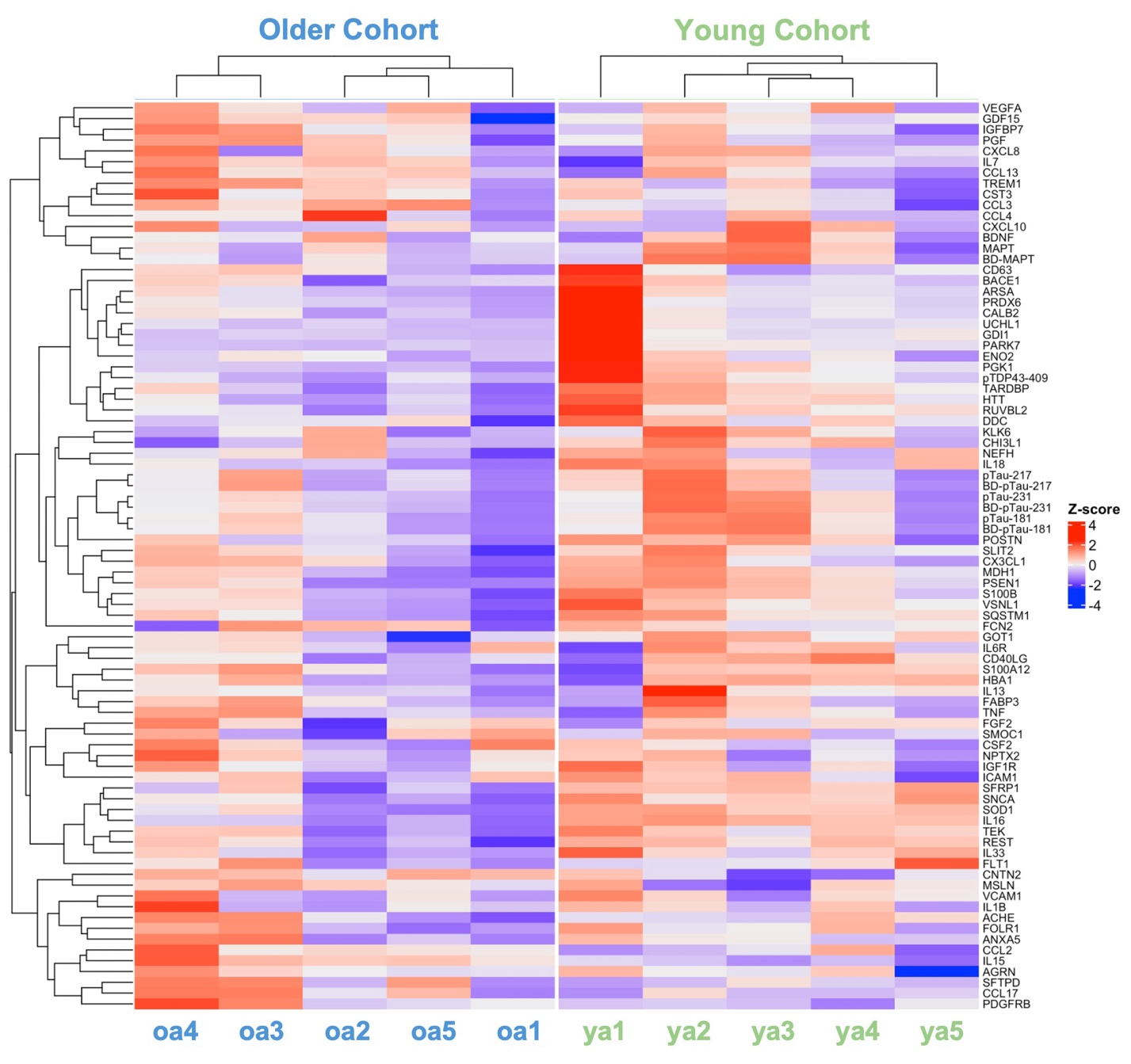

**Supplementary Fig. 5 | Hierarchical clustering of proteins detected in all ten dermal ISF samples. Heatmap of 84 targets in the older (n = 5) and young (n = 5) cohorts. Dilution-corrected NPQ values were standardized to row-wise z-scores. Samples were grouped by cohort for hierarchical clustering.** Data underlying this figure are provided in the **Source Data** file.

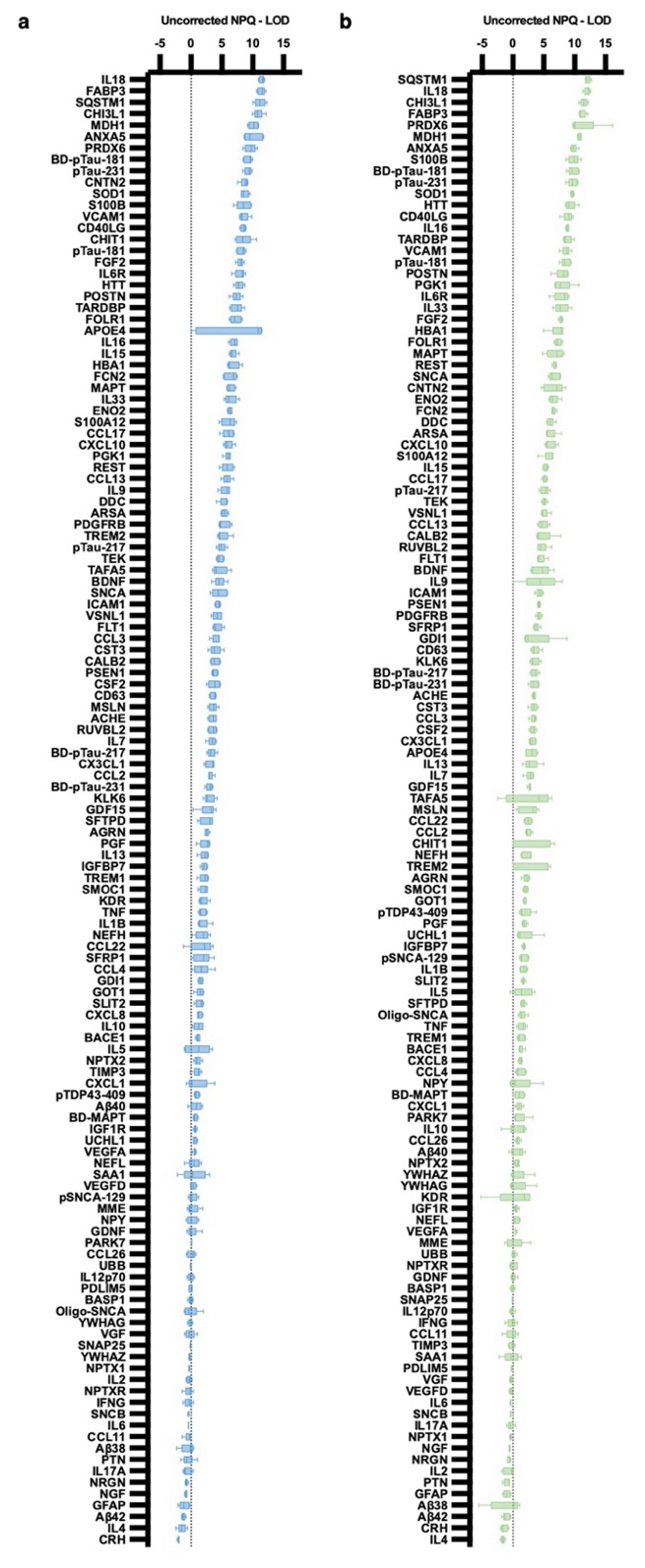

**Supplementary Fig. 6** **|** **Detectability of protein targets in dermal ISF by cohort using the NULISAseq CNS Disease Panel 120**. Tukey box plots showing the distribution of target-specific detectability (NPQ – LOD) in the **a**, older (n = 5) and **b**, young (n = 5) cohorts. Targets are ranked within each cohort in descending order of mean NPQ − LOD. APOE and CRP were excluded because NPQ values are not reported for sample types other than plasma or serum. The dotted line indicates the LOD threshold (NPQ − LOD = 0), with positive values representing measurements above the LOD. Center lines indicate medians, box limits indicate the interquartile range (IQR), whiskers extend to the most extreme values within 1.5 × IQR of the box limits, and points beyond the whiskers are shown individually. Data underlying this figure are provided in the **Source Data** file.

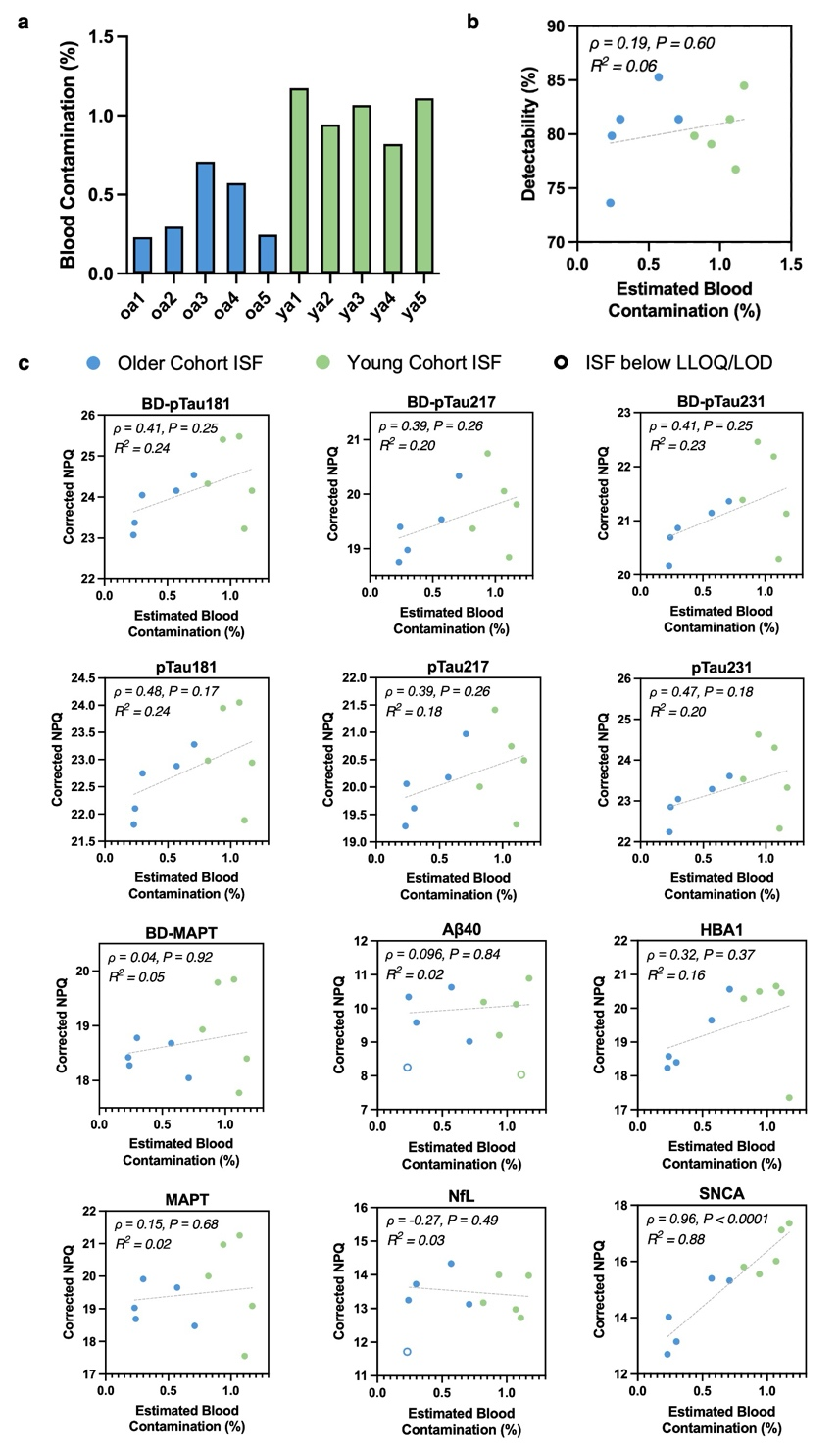

**Supplementary Fig. 7 | Estimated blood contamination in dermal ISF and its associations with target detectability and abundance. a**, Estimated blood contamination in ISF samples, determined from oxyhemoglobin absorbance at 414 nm using UV-visible spectrophotometry, corrected for the dilution factor and expressed as a percentage of whole blood. **b**, Association between estimated blood contamination and overall detectability (percentage of 129 evaluable targets above the limit of detection [LOD]) in the NULISAseq CNS Disease Panel 120. **c**, Associations between estimated blood contamination and dilution-corrected NPQ values for selected proteins. Spearman's ρ and exact two-sided P values are shown, along with linear regression fits and R^2^ values. Measurements below the LOD were excluded from statistical analyses. Data underlying this figure are provided in the **Source Data** file.

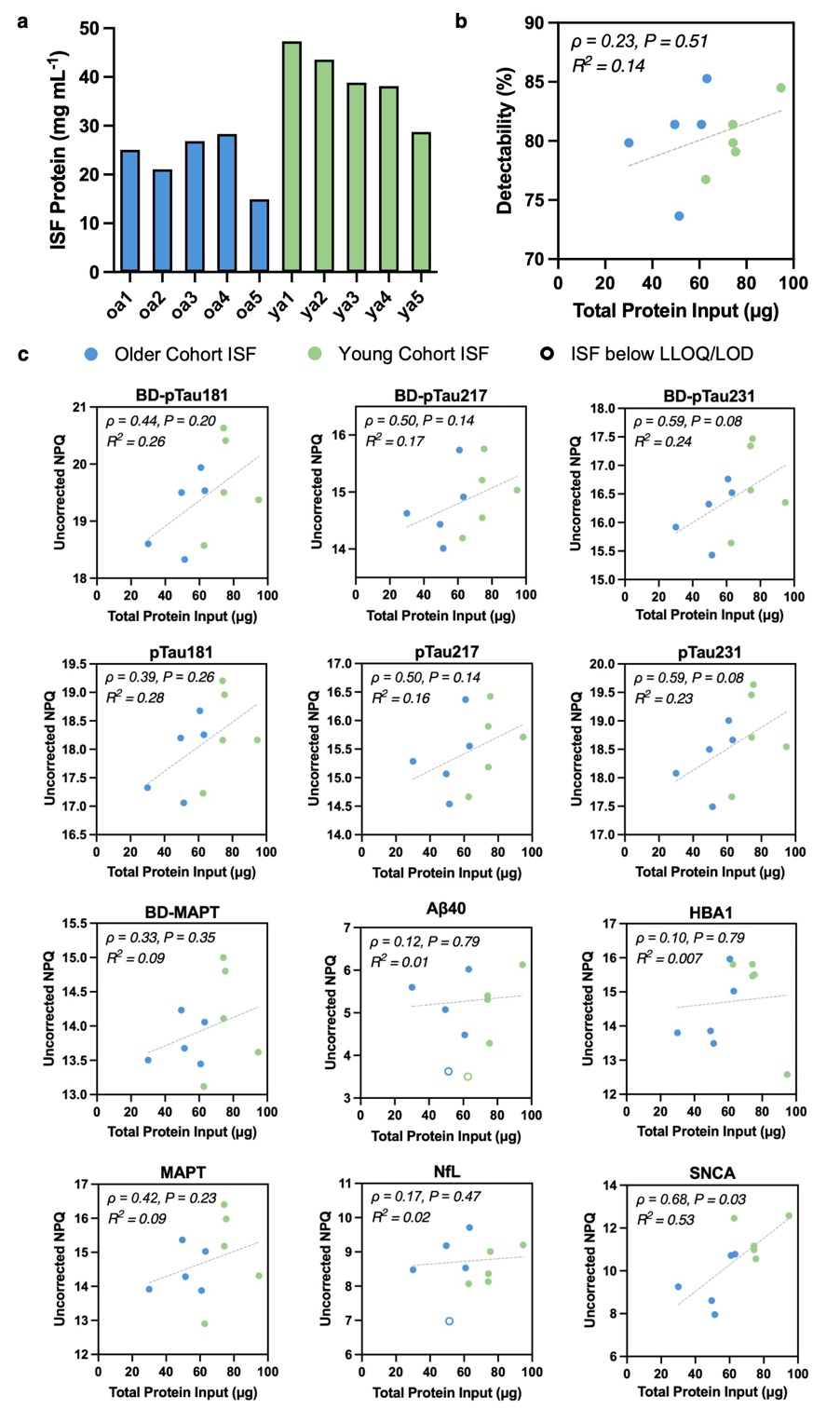

**Supplementary Fig. 8 | Total protein concentration in dermal ISF and associations of protein input with target detectability and abundance. a**, Total protein concentrations in individual ISF samples, measured in recovered eluates using the bicinchoninic acid (BCA) assay and corrected for the elution dilution factor. **b**, Association between total protein input and overall detectability (percentage of 129 evaluable targets above the LOD) of ISF samples in the NULISAseq CNS Disease Panel 120. Total protein input was calculated as a product of the protein concentration in the eluate and the volume of eluate loaded into the assay. **c**, Associations between total protein input and uncorrected NPQ values for selected proteins. Spearman's ρ and exact two-sided P values are shown, along with linear regression fits and R^2^ values. Measurements below the LOD were excluded from statistical analyses. Data underlying this figure are provided in the **Source Data** file.

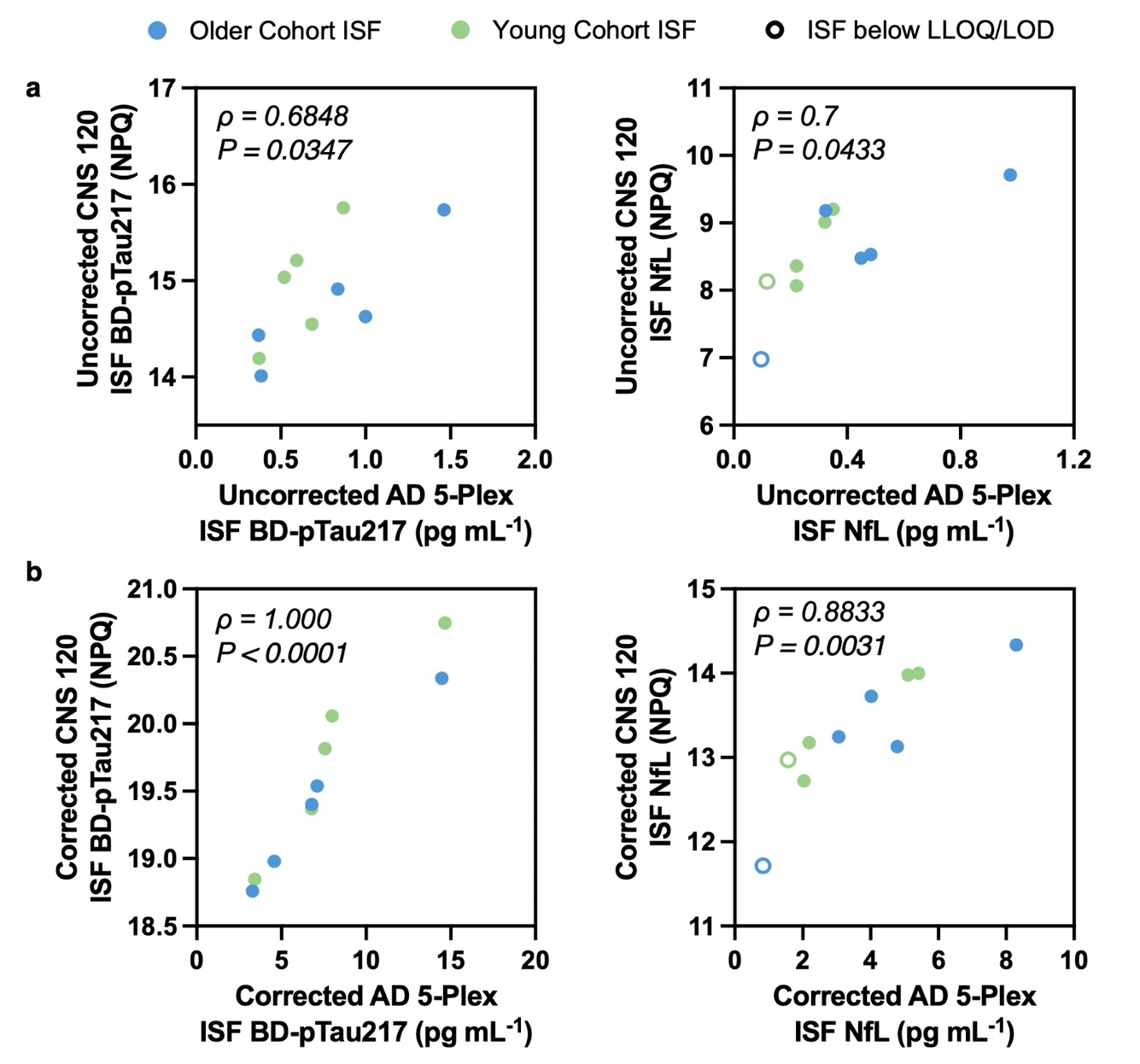

**Supplementary Fig. 9 | Cross-assay correlations of BD-pTau217 and NfL measurements between the NULISAqpcr AD 5-Plex assay and the NULISAseq CNS Disease Panel 120**. BD-pTau217 and NfL measurements in dermal ISF from the older and young cohorts compared between the two assays using **a**, uncorrected and **b**, dilution-corrected values with sample- and assay-specific dilution factors. AD 5-Plex measurements above the LOD but below the LLOQ were retained as estimated concentrations. One NfL measurement that was below the LOD in the NULISAseq CNS Disease Panel 120 was excluded from statistical analyses. Spearman’s ρ and two-sided P values are indicated. Data underlying this figure are provided in the **Source Data** file.

### Supplementary Tables

**Supplementary Table 1 |** Demographic and clinical characteristics of study participants

|  | **Older Cohort**  **(n = 5)** | **Young Cohort**  **(n = 5)** | **MS Cohort**  **(n = 7)** |
| --- | --- | --- | --- |
| **Age, mean (SD), years** | 73.2 (5.89) | 28.2 (3.11) | 32.1 (11.9) |
| **Sex, n (%) female** | 3 (60.0%) | 3 (60.0%) | 3 (42.9%) |
| **Race, n (%)** |  |  |  |
| Asian | 1 (20.0%) | 5 (100%) | 7 (100%) |
| White | 4 (80.0%) | 0 (0%) | 0 (0%) |
| **Ethnicity, n (%)** |  |  |  |
| Hispanic | 1 (20.0%) | 0 (0%) | 0 (0%) |
| Not Hispanic | 4 (80.0%) | 5 (100%) | 7 (100%) |

*Sex, race and ethnicity were self-reported. MS, mass spectrometry; SD, standard deviation.*

**Supplementary Table 2 |** Specifications of collection plates used for dermal ISF sampling

| **Collection Plate** | **Surface Area**  **(mm^2^)** | **Nominal Pressure (kPa)** | **Participant ID** |
| --- | --- | --- | --- |
| **Large** | 373 | 20 | oa1, oa2, ym1, ym2, ym3, ym4, ym5, ym6, ym7 |
| **Small** | 294 | 25 | oa3, oa4, oa5, ya1, ya2, ya3, ya4, ya5 |

**Supplementary Table 3 |** Sample-specific dilution factors (DFs) for the NULISAqpcr AD 5-Plex and NULISAseq CNS Disease Panel 120

| **Sample ID** | **V_ISF_ (μL)** | **V_DPBS_ (μL)** | **DF_Elution_** | **DF_AD 5-Plex_** | **CNS 120**  **V_Eluate Loaded_ (μL)** | **DF_CNS 120_** |
| --- | --- | --- | --- | --- | --- | --- |
| **oa1** | 15.79 | 100 | 7.33 | 8.56 | 15.02 | 26.85 |
| **oa2** | 10.40 | 100 | 10.62 | 12.38 | 25.00 | 23.35 |
| **oa3** | 13.35 | 100 | 8.49 | 9.91 | 19.24 | 24.27 |
| **oa4** | 15.90 | 100 | 7.29 | 8.50 | 16.26 | 24.66 |
| **oa5** | 20.72 | 100 | 5.83 | 6.80 | 11.72 | 27.34 |
| **ya1** | 26.11 | 300 | 12.49 | 14.57 | 25.00 | 27.48 |
| **ya2** | 22.3 | 300 | 14.45 | 16.86 | 25.00 | 31.80 |
| **ya3** | 28.53 | 300 | 11.52 | 13.43 | 22.00 | 28.79 |
| **ya4** | 40.02 | 300 | 8.50 | 9.91 | 16.54 | 28.25 |
| **ya5** | 43.50 | 300 | 7.90 | 9.21 | 17.23 | 25.21 |

**Supplementary Table 4 |** Limits of detection and quantification for the NULISAqpcr AD 5-Plex assay.

| **Target** | **LOD (pg mL^-1^)** | **LLOQ (pg mL^-1^)** | **ULOQ (pg mL^-1^)** |
| --- | --- | --- | --- |
| **BD-pTau217** | 0.0169 | 0.14 | 35,800 |
| **Aβ42** | 0.904 | 1.93 | 989 |
| **NfL** | 0.0126 | 0.13 | 68,000 |
| **GFAP** | 0.0283 | 0.15 | 77,800 |

*LOD, limit of detection; LLOQ, lower limit of quantification; ULOQ, upper limit of quantification.*
